# Targeting metabolic dysfunction restores lactate dynamics, reduces microglia, and reverses amyloid-associated NREM sleep loss

**DOI:** 10.64898/2026.12.11.773411

**Authors:** Caitlin M. Carroll, Clair C. Ashley, Nicholas J. Constantino, Riley E. Irmen, J. Andy Snipes, Amunet Jacobs, Isaiah O. Stephens, Samantha Vincent, Lance A. Johnson, Robert W. Gould, Shannon L. Macauley

**Author notes:** Co-First Authors (Caitlin M. Carroll, Clair C. Ashley). Co-Second Authors (Nicholas J. Constantino, Riley E. Irmen). **Corresponding author** Corresponding author: Shannon L. Macauley, Associate Professor, Department of Physiology, University of Kentucky, 760 Press Avenue, Lexington, KY, 40508.

## Abstract

Sleep loss and metabolic dysfunction emerge early in the progression of Alzheimer’s disease (AD), yet the mechanisms linking these processes remain poorly understood. Here, we show that disrupted brain lactate dynamics are associated with microglial metabolic reprogramming and amyloid-associated NREM sleep loss and demonstrate that these abnormalities are reversible through metabolic intervention. Using simultaneous EEG/EMG recordings and hippocampal biosensors in APPswe/PSEN1dE9 (APP/PS1) mice, we show that interstitial fluid (ISF) lactate, not glucose, is tightly coupled to sleep/wake states, increasing during wake and falling during NREM sleep. As amyloid plaques develop, ISF lactate becomes elevated and loses its normal sleep/wake fluctuations, coinciding with reduced delta power, increased alpha intrusions, and fragmented NREM sleep. Importantly, elevating ISF lactate alone is sufficient to increase cortical excitability and disrupt NREM sleep, establishing lactate as a regulator of sleep rather than a simple metabolic correlate of sleep/wake states. Within the peri-plaque microenvironment, disease-reactive microglia increase expression of lactate dehydrogenase A (LDHA), the enzyme responsible for lactate production, suggesting reactive microglia contribute to local lactate elevations. Given whole-body changes in glucose and lipid metabolism, we investigated whether metformin could restore metabolic homeostasis and rescue sleep in APP/PS1 mice. Both acute and chronic metformin treatment rescued NREM sleep, reduced disease-reactive microglia, and restored ISF lactate dynamics. Microglial depletion studies confirmed microglia underlie both elevations in ISF lactate and NREM sleep loss. Together, these findings reveal a previously underappreciated relationship between amyloid pathology, microglial metabolic reprogramming, and lactate-dependent sleep dysregulation, highlighting metabolic and microglial pathways as modifiable regulators of NREM sleep in AD.

## Introduction

Alzheimer’s disease (AD) is the most common form of dementia and has a complex pathophysiology that extends beyond the aggregation of amyloid-beta (Aβ) and tau (1–4). Metabolic dysfunction occurs early in the Alzheimer’s cascade and functions as both a risk factor for and consequence of AD pathogenesis(5–12). Despite this, it is unclear how Aβ or tau independently impact brain and peripheral metabolism, and whether metabolic dysfunction feeds-forward to impact modifiable risk factors, like sleep. Similar to metabolism, sleep has a bidirectional relationship with AD (13, 14) where sleep disturbances increase AD risk and amyloid plaques are linked to sleep impairments early in AD (15–21). It is well established that sleep loss negatively impacts peripheral metabolism by increasing the incidence of glucose intolerance, insulin resistance, metabolic syndrome, and type-2-diabetes (5, 22–31). Together, this suggests that metabolic dysfunction and sleep loss interrelate and may play a role in AD pathogenesis.

Sleep and metabolism are closely connected, where each vigilance state (wake, NREM, and REM) has its own metabolic signature (32–35). For instance, glucose consumption and metabolic rates increase shortly after waking and stay elevated during wake(34, 36). Glycolytic flux also shifts rapidly with sleep/wake transitions(37–39). Interstitial fluid (ISF) lactate, a byproduct of glycolysis, not only has a diurnal rhythm(40, 41) but also rises upon waking and drops with NREM sleep, suggesting a role as a regulator of sleep/wake states(42–44). Changes in fuel preference and utilization- key features of metabolic health and metabolic flexibility(12)- are not only affected by circadian rhythms and sleep, but also by pathology(12). Disease-associated microglia (DAMs), a dominant feature of AD, increase glucose uptake in response to Aβ and undergo a shift from mitochondrial oxidative metabolism to glycolysis(45–47). Reactive microglia also store and metabolize lipids, while exacerbating AD pathology through the production of inflammatory cytokines, reactive oxygen species, and lysosomal dysfunction (48–53). Previous work from our group showed that ISF lactate increases with amyloid plaques and that peri-plaque microglia are a major source of lactate in the Alzheimer’s brain(4). We demonstrated that microglia promote plaque-associated sleep loss, with microglial depletion restoring ∼2 hours of sleep per day without altering plaque burden (54). However, to date, no studies have explored whether metabolic changes mediate the microglia contribution to sleep loss, whether this process is reversible, or whether this is a viable therapeutic approach to restore sleep in AD.

Here, we tested whether amyloid pathology disrupts sleep by altering brain and systemic metabolism, with a focus on interstitial fluid (ISF) lactate as a metabolic regulator of vigilance states. Using simultaneous EEG/EMG recordings and intrahippocampal biosensors for ISF lactate and glucose across disease progression in APP/PS1 mice, we identify early, plaque-associated disruptions in lactate dynamics that coincide with impaired NREM sleep and sleep fragmentation. We further demonstrate that amyloid plaques create a highly glycolytic, peri-plaque microenvironment, characterized by increased expression of lactate dehydrogenase A (Ldha), the enzyme responsible for lactate production, providing a mechanistic basis for elevations in lactate levels. We show that increased ISF lactate levels are sufficient to promote wake and alter cortical excitability, underscoring the important relationship between metabolism and sleep. Lastly, we show that metabolic intervention with metformin, a first line anti-diabetic and anti-aging medication known to restore metabolic homeostasis, reduces disease-reactive microglia, reduces ISF lactate levels, restores lactate dynamics, and improves NREM sleep.

We further confirm that microglia contribute to NREM sleep loss in APP/PS1 mice by using a microglial depletion strategy with the CSF1R inhibitor, PLX3397. Here, acute microglial depletion reduces ISF lactate, restores sleep/wake lactate dynamics, and rescues sleep without affecting amyloid burden, consistent with our acute metformin studies and previous work(54). Together, this work supports a model in which the microglial response to amyloid plaques shifts the metabolic microenvironment to increase lactate production, which feeds forward to increase excitatory activity and disrupt NREM sleep. Importantly, targeting metabolic dysfunction with metformin can not only restore lactate dynamics but reduce reactive microglia and restore NREM sleep.

## Methods

### Mice

Female APPswe/PS1ΔE9 on a B6C3 background (APP/PS1) (55) and age-matched WT littermates (3-, 6-, and 9-months old) were used in all experiments. Separate cohorts were used at each time point. Mice had access to food (Teklad Global 18% Protein Rodent Diet, Envigo; 18.6% protein, 6.2% fat, and 44.2% carbohydrate) and water *ad libitum* and were housed on a 12:12 light/dark cycle. All procedures were carried out in accordance with an approved IACUC protocol from Wake Forest University School of Medicine and University of Kentucky.

### Glucose Tolerance Test

Mice were fasted for four hours prior to a fasting blood glucose measure. An intraperitoneal (IP) glucose bolus (2g/kg; = 6-10 mice/group) and peripheral changes in glucose were measured by a glucometer (Contour, Bayer) at 15, 30, 45, 60, 90, and 120 minutes post injection..

### TSE Peripheral Metabolic Phenotyping

Peripheral metabolism was characterized using the Phenomaster system (TSE Systems Inc). Mice (*n* = 4-14/group) were individually housed in experimental chambers maintained on a 12:12 light/dark cycle with *ad libitum* access to food and water. Mice were allowed to adjust to experimental chambers for 48 hours before recordings began. Measurements of the chambers were taken every 13 minutes and time locked across experimental groups. All analyses were performed using TSE Systems provided software packages.

### BV2 Cell Culture and Glucose/Lactate Measurements

BV2 microglial cells were maintained in DMEM/F-12 supplemented with 10% fetal bovine serum (FBS), 1× GlutaMAX, and 1% penicillin-streptomycin at 37°C and 5% CO₂. Synthetic amyloid-β (1–42) (AnaSpec, Fremont, CA, USA) was prepared as previously described (Stephens and Johnson, 2025). Briefly, Aβ42 was dissolved in hexafluoroisopropanol, aliquoted, dried, and stored at −20°C. Prior to treatment, Aβ42 was resuspended in DMSO, sonicated for 10 min, diluted to 25 µM in phenol red-free DMEM/F-12, and incubated at 4°C for 24 h. BV2 cells were subsequently treated with 1.5 µM Aβ42 or vehicle control for 24 h. Following treatment, conditioned media were collected and glucose and lactate concentrations were quantified to assess glucose consumption and lactate release using YSI Analyzer as previously described(56–58).

### Metformin Treatment

APP/PS1 mice were given metformin in their drinking water (900mg metformin in 500mls drinking water; 1.8mg/mL; TCI America, M2009) for either 7 days (acute) or 3 months (chronic)(59) at 6 months of age. Mice were grouped housed and had free access to water for the duration of each study. Control mice were untreated with drinking water alone.

### Surgery

Mice were anesthetized with isoflurane for stereotaxic implantation of guide cannulas (MD-2255, BASi Research Products) bilaterally into the hippocampus as previously described (from bregma, A/P -3mm, M/L +/-3mm, D/V -1.8mm) (43). For EEG recording, two stainless steel bone screws (MD-1310, BASi Research Products) were placed as EEG leads in the skull on the right frontal cortex (A/P 1mm, M/L -1mm) and left parietal cortex (A/P -2 mm, M/L -1mm). A third screw was placed on the cerebellum (A/P -6mm, M/L 0mm) for reference. Insulated wire leads were soldered to a headmount (8402, Pinnacle Technology) and wrapped around implanted screws for EEG recordings. Attached stainless steel wire leads were inserted directly into the neck musculature for EMG recordings. All cannulas, screws, wires, and headmount were affixed to the skull using dental acrylic. Mice were placed into sampling cages (Pinnacle Technology) to recover and maintained on a 12:12 light/dark cycle.

### Biosensor Calibration

Prior to implantation, *in vitro* calibration of individual biosensors was performed in PBS at 37°, according to the manufacturer’s instructions and as previously described (42, 43). Briefly, biosensors were attached to the calibration test stage hardware (7052, Pinnacle Technology) and allowed to reach baseline. Specific analyte (L-Lactate, D-Glucose, L-Glutamic acid) and interference (ascorbic acid) injections of a known concentration were introduced to the testing solution. All biosensors used in these experiments showed robust response to the specific analyte and no significant response to the interferents. Every biosensor had a calibration constant used for analyses, which was calculated as the average response to the analyte injections.

### Biosensor Recording

Biosensor recording procedures were followed as previously described (43). Briefly, 24 hours post-surgery, mice (n = 6-8 per age and genotype) were anesthetized for the implantation of two amperometric biosensors specific for either glucose, lactate, or glutamate (7004, Pinnacle Technology) into the guide cannula. Biosensors were connected to a preamplifier (100x amplification, EEG high pass filter: 0.5 Hz, EMG high pass filter: 10 Hz) and attached to the mouse’s headmount. The preamplifier was connected to the acquisition system (8401, Pinnacle Technology) for data collection at a sampling rate of 250 Hz for EEG/EMG channels and 1 Hz for biosensor channels. This set-up allows for unrestrained movement throughout the experiments in unanesthetized mice. Biosensor values were allowed to reach a stable baseline (∼24 hours) before experimental recordings began using Sirenia Acquisition software. For acute metformin experiments, recordings consisted of 24-hour baseline recording period, followed by 7 days of treatment with metformin in their drinking water (900mg metformin in 500mls drinking water; 1.8mg/mL; TCI America, M2009) and post treatment recordings. All biosensor data was exported from Sirenia software, combined into 10-second bins, and converted from nanoamp (nA) to millimolar (mM) using the pre-defined biosensor calibration constant.

### Sleep/Wake, Power Spectral, and Biosensor Analysis

EEG/EMG data were exported from the acquisition software and scored in 10-second epochs by hand according to conventional classifications for wake, NREM, and REM using Sirenia Sleep Software. Power spectral analyses were calculated using Sirenia Sleep Pro Software (Pinnacle Technology). Briefly, we used a Fast Fourier transform (Hann window) to calculate power spectra for all artifact-free epochs. Data was separated into pre-defined frequency bins (Delta 0.5-4 Hz, Theta 4-8 Hz, Alpha 8-13 Hz, Sigma 12-15 Hz, Beta 13-30 Hz, Gamma 30-50 Hz, High Gamma 50-100 Hz) for each 10 second epoch. Relative power within each band was calculated as a percent of total power for each sleep state. ISF lactate biosensor traces with sleep-wake states were created using MATLAB for visualization purposes. Briefly, biosensor data was exported from Sirenia sleep. nA values were converted to µM values using the biosensor calibration value obtained via calibration guidelines from the manufacturer, as previously described. These values were binned for every 10 seconds to match 10 second sleep epochs. Using a hamplewindow filter from MATLAB (hampel), biosensor outlier values were removed using a sliding window of 60 points, with a threshold of 3 standard deviations. Next, biosensor data were smoothed to reduce high frequency noise using a butterworth filter (butter) in MATLAB. A 4th order butterworth filter with a frequency cutoff of 0.1 Hz was used to attenuate noise in the signal. Filtered biosensor data were aligned with sleep-wake state (Wake, NREM, REM) classifications and then graphed over time. Representative hypnograms for each animal were generated using MATLAB based on manually scored sleep data from Sirenia sleep in 10 second epochs. Sleep states were encoded as follows: Wake = 2, NREM = 1, REM = 0. State durations were accumulated to generate a continuous time axis in hours. Hypnograms were plotted using the polyshape function in MATLAB, with wake, NREM and REM plotted in blue, orange and green, respectively. To analyze ISF lactate dynamics after wake to NREM transitions, we identified sustained bouts of NREM sleep (10 minutes) after a wake to NREM transition(40). As previously described, ISF lactate values were converted to a percent change of the 60 second baseline period immediately preceding the transition. As rodent sleep is not consolidated, we identified multiple transitions throughout the dark period for each animal and calculated a within-animal average before creating an average for each group. Additionally, because we did not have video to assess the mouse’s behavior prior to the transition, we used a 60-second baseline period to capture ISF lactate dynamics immediately before the transition. This allowed us to identify acute, transition-associated changes in ISF lactate levels rather than larger trends in ISF lactate dynamics across diurnal cycles. Spectral decomposition was used to parameterize power spectra into aperiodic and periodic components, the fitting oscillations and one over f (FOOOF) algorithm was used in Python as previously described(60, 61). Briefly, power spectral density during wake was imported and analyzed in Python for both control and lactate injection conditions. Across both groups, the FOOOF parameters were peak_width limits = [1-8], aperiodic_mode = ‘knee’, and fit_range = 2-40 Hz. For the aperiodic component, or the background of the power spectra, the exponent, or slope, reports excitation relative to inhibition. The knee frequency indicates the curvature or bend of the aperiodic fit. Offset indicates a vertical shift of the aperiodic background in log10 power. The periodic component reports the oscillatory rhythms and peaks above the background of the power spectra.

### PLX Treatment and EEG/EMG/Biosensor Analysis

Female APP/PS1 mice (n = 8), 6–7 months of age, were implanted with EEG/EMG electrodes and a biosensor guide cannula in the right hemisphere. Following 3 day recovery, baseline EEG/EMG recordings were collected for 72 hours while mice were maintained on control chow (AIN-76A diet). Mice were then switched to an AIN-76A diet containing the CSF1R inhibitor pexidartinib (PLX3397, 1200 ppm) to deplete microglia(54). The PLX3397 diet was replaced every 3 days. Following 14 days of PLX3397 treatment, lactate biosensors were inserted, and simultaneous EEG/EMG and ISF lactate recordings were initiated. Mice remained on the PLX3397 diet throughout the recording period and were perfused on Day 20 for postmortem tissue analysis.

### *In Vivo* Microdialysis

In vivo microdialysis was performed as previously described(56, 62). Briefly, a guide cannula was implanted into the hippocampus and in vivo microdialysis with a 38kDa probe was performed as previously described(57). Hippocampal interstitial fluid (ISF) was collected in hourly fractions for 3 days. ISF Aβ concentrations were quantified as previously described(56, 62).

### Bulk RNA Sequencing

RNA isolation was performed on the posterior cortex of APP/PS1 (metformin treated and untreated) and WT mice as previously described(63). Briefly, 500µL of TRIzol was homogenized with cortical tissue in a centrifuge tube using a plastic pestle for 1 minute and left to sit for 5 minutes. 100µL of chloroform was added to each sample and vigorously shaken for 15 seconds and allowed to sit for 3 minutes. Samples were spun at 12000 x g for 10 minutes at 4^ο^C. Chloroform was removed and 200µL of 70% ethanol was added to samples and purified using RNeasy columns and reagents (QIAGEN) per manufacturer’s instructions. RNA concentrations were measured by loading 2µL of sample onto a Take3 Microplate and RNA measurements were made using Biotek Synergy H1 microplate reader using the Gen5 Take3 software module. Isolated RNA samples were sent for bulk RNA sequencing (Novogene Co., Ltd) for sample quantitation, integrity, and purity using Agilent 5400. DESeq2 was performed using a threshold of p<0.05. Enrichr and Metascape pathway analysis was used for all significant DEGs with log2(fold change)>1 for upregulated genes and log2(fold change)<-1 for downregulated genes. SR Plot was used for data visualization.

### Quantification of Aβ Deposition

Mice were anesthetized with isoflurane and transcardially perfused with heparinized phosphate buffered saline (PBS). Brains were removed and immediately fixed in 4% paraformaldehyde for 48 hrs at 4°C. The brains were then cryoprotected in 30% sucrose at 4°C. Brains were sectioned on a freezing microtome at a thickness of 50µm. Serial sections through the anterior-posterior aspect of the hippocampus were immunostained for Aβ deposition. To stain for Aβ, we used a biotinylated, HJ3.4 antibody (anti-Aβ1–13, mouse monoclonal antibody generated in-house; 0.1mg/mL, 1:1000). Slices were developed using a Vectastain ABC kit (PK-6100, Vector Labs) and DAB reaction (ICN980681, Fisher Scientific). Sections were imaged using a NanoZoomer slide scanner (Hamamatsu Photonics) and the percent area stained was quantified by a blinded researcher as previously described (64, 65).

### Immunofluorescent Staining

Free floating 40µm sections were used for immunofluorescence staining, with three sections stained per animal. Briefly, sections were blocked in 1xTBS + 0.1% Triton X-100 with 5% normal donkey serum, then incubated with primary antibodies diluted in 1xTBS + 0.1% Triton X-100 with 1% normal donkey serum at 4°C overnight (1:200 Rat Cd68, BioRad, #MCA1957; 1:2000 Rabbit Iba1, Wako, #019-19741; 1:500 Rat GFAP, Invitrogen, #13-0300), 1:200 Rat Clec7a (anti-mDectin-1-IgG), InvivoGen, #mabg-mdect; 1:200 Rabbit Tmem119, Cell Signaling, #90840; 1:250 Rabbit Ldha, Proteintech, #21799-1-AP. The sections were then washed and incubated for 60 minutes at room temperature with secondary antibodies (1:500 Alexa Fluor antibodies) in 1xTBS + 0.1% Triton X-100. After washing in 1xTBS, the sections then underwent the staining protocol for Amylo-Glo® RTD™ solution (Biosensis, #TR-300-AG). In short, they were incubated in 70% ethanol for 5 minutes, washed in milliQ water for 2 minutes, incubated in 1x Amylo-Glo for 10 minutes, incubated in 1xPBS (pH 6.8) for 5 minutes, and then briefly washed in milliQ water for 15 seconds. Sections were mounted onto Avantor VWR Superfrost Plus slides, allowed to dry, and cover slipped using EMD Millipore FluorSave Reagent.

### Image Acquisition and Analysis

Confocal images were obtained using a Nikon AXR Confocal Microscope at 40 × magnification using 0.7 AU and optically zoomed using the Nyquist function. Image settings were adjusted on a negative control section that was only incubated with secondary antibodies to avoid non-specific signals and tissue auto-fluorescence. The same imaging settings were used for all images within each experiment to ensure consistency, and Z-stacks were generated using an axial step of 1 and converted to TIFFs using NIS elements software. 3D reconstruction and quantification of Ldha staining were performed on 40x field of view (FOV) confocal images, with 3 cortical FOVs per animal. Z-stack images were imported into Imaris v10.2 (Bitplane, Oxford Instruments), and three-dimensional renderings of fluorescent signal were generated using the Surfaces function. To quantify the amount of Ldha within Iba1, a new masked channel was created that consisted only of Ldha + staining present within the Iba1+ surfaces, and a new surface was created from that channel to generate statistics. Statistics from three cortical fields of view were averaged together for each animal and grouped within each genotype or experimental condition. Total Ldha+ surface volume was normalized to the total image volume, and Ldha within Iba1 surface volume was normalized to total Iba1+ surface volume to account for plaque-associated increases in Iba1. For all other staining quantification, full sections were scanned on an Axioscan Z7 at either 20x (Iba1, Cd68, Amylo-Glo) or 40x magnification with identical optical settings, and brain regions of interest (ROIs) were annotated by a blinded researcher using Indica Labs HALO software. Quantification was performed using the Indica FL Colocalization Analysis and the Indica HALO spatial plot function. Measurements from all three sections were averaged within each animal, with individual animal averages subsequently used to determine group means for each genotype and/or age.

### Jonckheere-Terpstra-Kendall (JTK) analysis

Biosensor and indirect calorimetry data were processed to average groups values for each Zeitgeber Timepoint (ZT). JTK analysis was performed using R package MetaCycle as previously described(37, 66). Period measured average cycle in time of each rhythm, lag indicates ZT of peak, and amplitude indicates the average difference between peak and trough for each rhythm.

### Statistical Analysis

All statistical analysis was done using GraphPad Prism 10 (GraphPad Software, LLC) or Partek Flow Software. All data is reported as means with +/- SEM. Specific statistical tests used were as follows:

Figure 1: 1-way ANOVA with Tukey’s multiple comparisons correction; unpaired t-tests; 2-way ANOVAs with Tukey’s or Sidak’s post-hoc correction for multiple comparisons.

**Figure 1.**
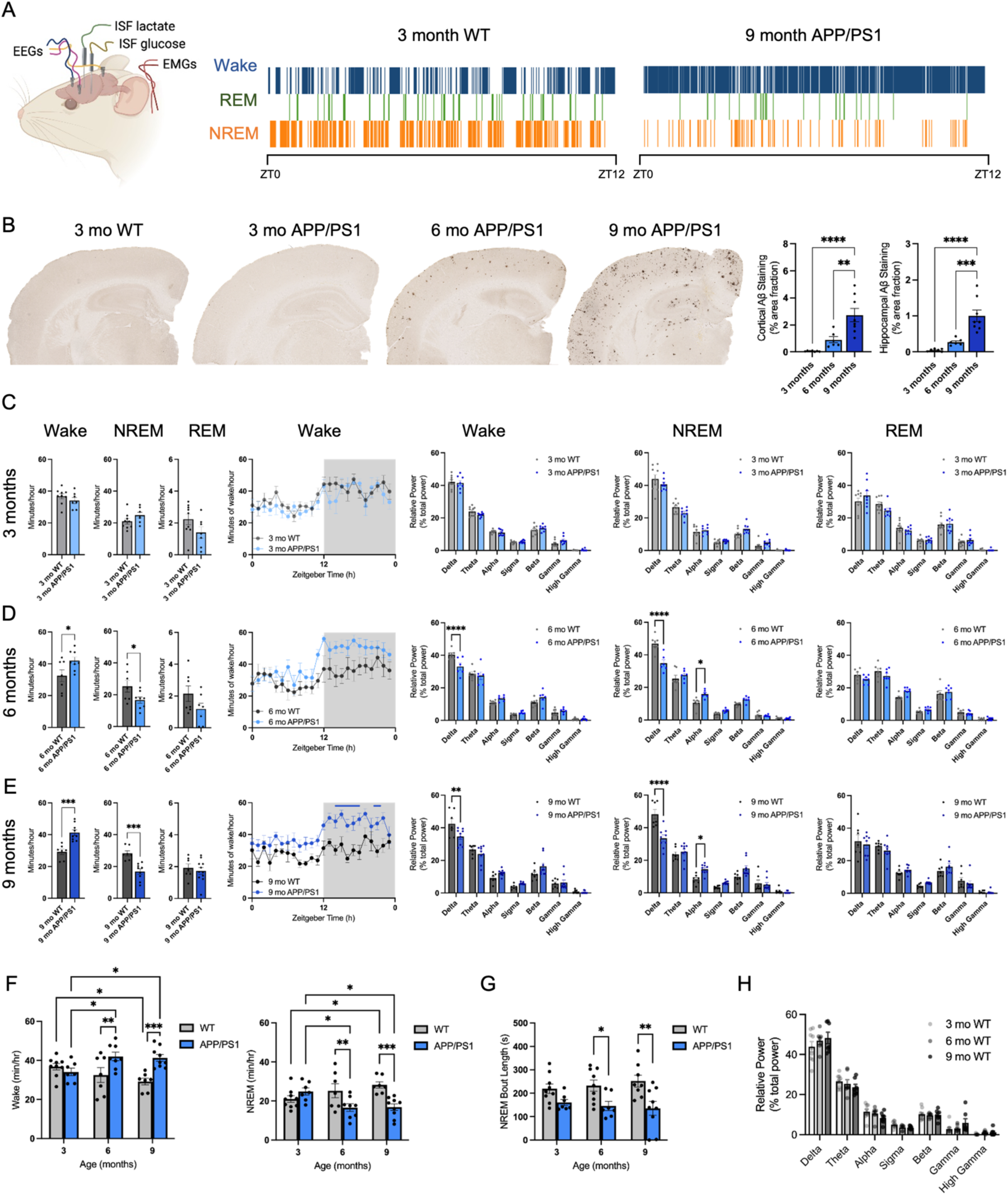
Aβ pathology disrupts slow wave sleep through changes in delta and alpha power. (A) Schematic of EEG/EMG/biosensor implants with representative hypnogram from 3 month WT and 9 month APP/PS1 mice during the light period (ZT0-ZT12). (B) Representative images of Aβ deposition in 3, 6, and 9 month APP/PS1 mice compared to WT controls. Aβ deposition increases in a stepwise fashion from 3 to 9 months old in the cortex (p<0.0001) and hippocampus (p<0.0001) of APP/PS1 mice. (C) Sleep macro-architecture and relative power are not changed in 3 month APP/PS1 mice compared to age-matched WT controls. (D) By 6 months, APP/PS1 mice spent more time awake (p<0.05), and less time in NREM sleep (p<0.05) over a 24-hour period. Decreased delta power during wake (p<0.0001) and NREM (p<0.001) accompany NREM loss. Elevations in alpha power also occur during NREM sleep (p<0.05). (E) By 9 months, APP/PS1 mice spent more time in wake (p<0.001) and less time in NREM (p<0.001) compared to age-matched WT mice. The early dark period (ZT 13,15-16; p<0.05) is selectively vulnerable to changes in NREM sleep. Aβ pathology continues to selectively disrupt delta and alpha power, with decreased delta power during wake (p<0.01) and NREM (p<0.0001) and increased alpha power during NREM (p<0.05). (F) When comparing all groups and ages, APP/PS1 mice spent more time in wake and less time in NREM at 6 months. This phenotype is also observed at 9 months, but does not worsen with pathology. WT mice, however, increase time in NREM at 9 months. (G) NREM sleep loss is associated with decreased bout length beginning at 6 months. (H) Normal aging does not change relative EEG power. Data reported as means ± SEM. n = 6-10 mice/group. Significance determined using unpaired t tests, 1-way or 2-way ANOVA with Sidak’s or Tukey post-hoc tests.

Figure 2: 1-way ANOVA with Sidak’s multiple comparisons correction; 2-way ANOVA with Sidak’s post-hoc correction for multiple comparisons; unpaired t-tests.

**Figure 2.**
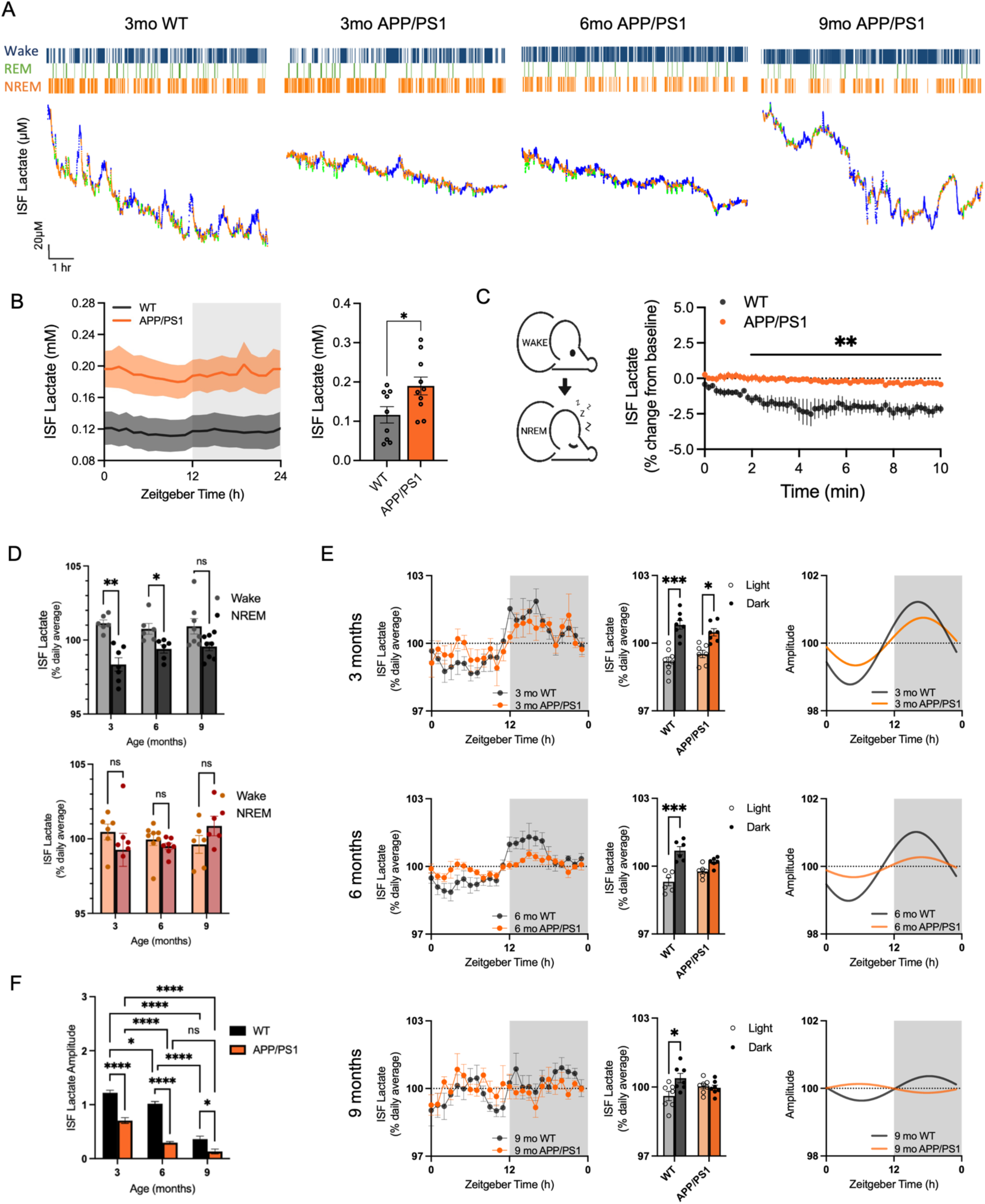
ISF lactate dynamics are disrupted early in disease progression in APP/PS1 mice. (A) Sample traces of ISF lactate dynamics over the light period (ZT0-ZT12) relative to sleep/wake states in 3, 6, and 9 month APP/PS1 compared to WT mice, color coded for time spent in wake (blue), NREM (orange), and REM (green). In WT mice, lactate rises with bouts of wake and drop with transitions to NREM. In APP/PS1 mice, sleep/wake ISF lactate dynamics change as early as 3 months and progressively worsen with age. (B) Absolute concentration of ISF lactate (mmol/L; mM) is elevated in 6 month APP/PS1 mice compared to WT. (C) Wake to NREM transitions are accompanied by immediate drops in ISF lactate levels in WT mice. ISF lactate levels remain elevated in 6 month APP/PS1 mice (p<0.05). (D) ISF lactate is higher during bouts of wake compared to NREM in WT mice (p<0.05). Sleep-wake differences in ISF lactate are absent in APP/PS1 mice as early as 3 months. (E) ISF lactate exhibits a diurnal rhythm, peaking in the dark period and dropping in the light period in 3 month APP/PS1 and WT mice (p<0.0001; p<0.01). This rhythm is lost by 6 month APP/PS1 mice but maintained in age-matched WT mice (p<0.0001) until 9 months. (F) Cosinor analysis revealed the amplitude of the ISF lactate diurnal rhythm first decreased with Aβ pathology at 3 months (p<0.0001). Data reported as means ± SEM. n = 6-8 mice/group. Significance determined using either unpaired t-tests or 1-way or 2-way ANOVA with Sidak’s or Dunnett’s post-hoc corrections. *p<0.05, **p<0.01, ***p<0.001, ****p<0.0001

Figure 3: 1-way ANOVA with Sidak’s post-hoc corrections; 2-way ANOVA with Dunnett’s post-hoc corrections for multiple comparisons; paired and unpaired t-tests.

**Figure 3.**
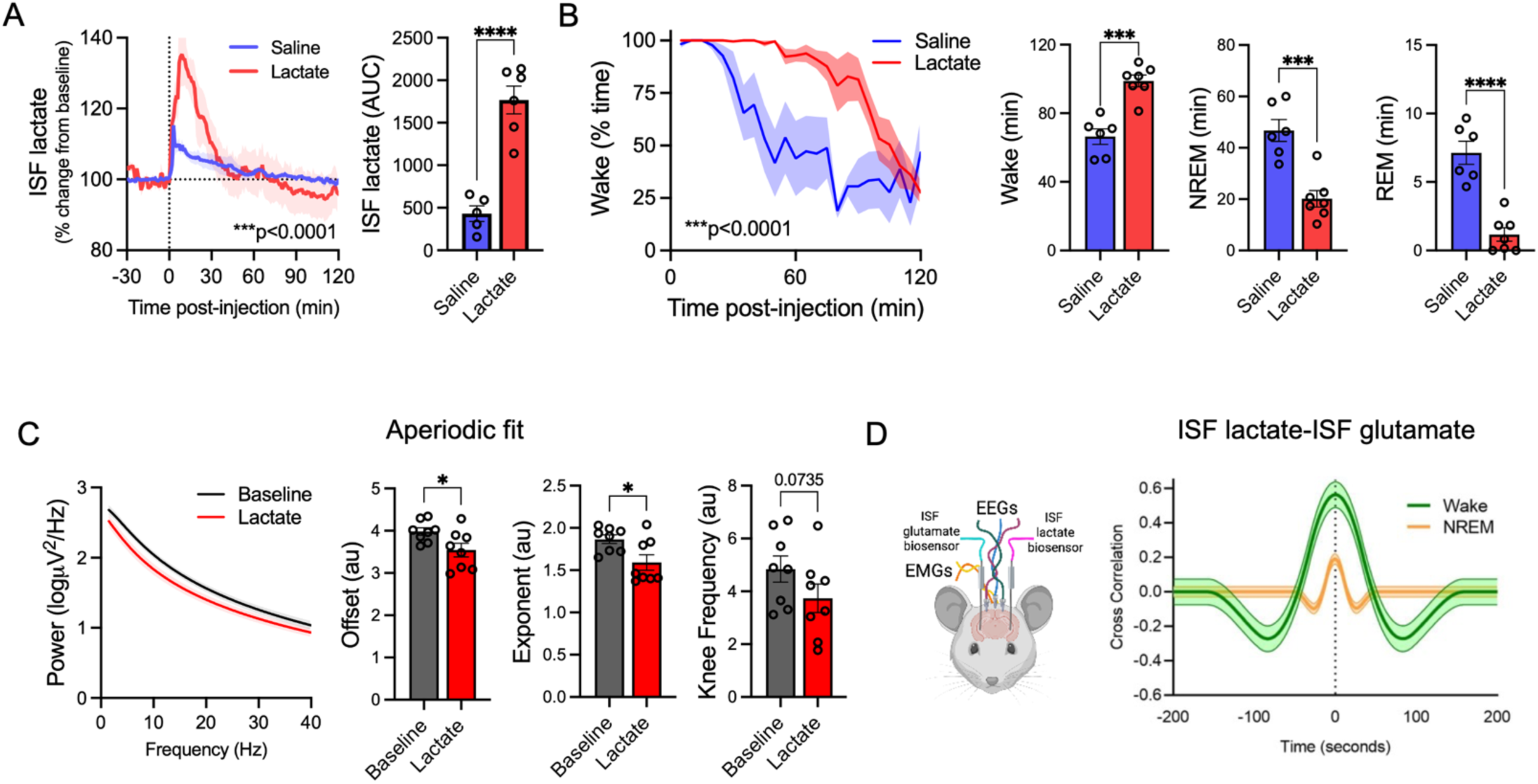
Increased ISF lactate is sufficient to drive sleep loss. (A) Lactate or saline was injected (2g/kg; ip) in 3 month WT mice causing increased ISF lactate compared to saline controls. (B) Elevations in lactate were associated with increased time spent in wake (p<0.001) and reductions in NREM and REM sleep (p<0.0001). (C) EEG spectral decomposition revealed reduced exponent (slope; p<0.05), offset (gain; p<0.05), and knee frequency (high frequency shift; p<0.0735) of the aperiodic component, confirming increased cortical excitation. (D) Cross correlation function (CCF) of ISF lactate and ISF glutamate biosensors across wake and NREM confirm that lactate and glutamate oscillate together. Data reported as means ± SEM. n = 5-9 mice/group. Significance determined using either two-way or one-way ANOVA with Sidak’s or Dunnett’s post-hoc corrections or paired or unpaired t-tests. *p<0.05, **p<0.01, ***p<0.001, ****p<0.0001

Figure 4: 1-way ANOVA with Tukey’s correction for multiple comparisons; Unpaired t-tests.

**Figure 4.**
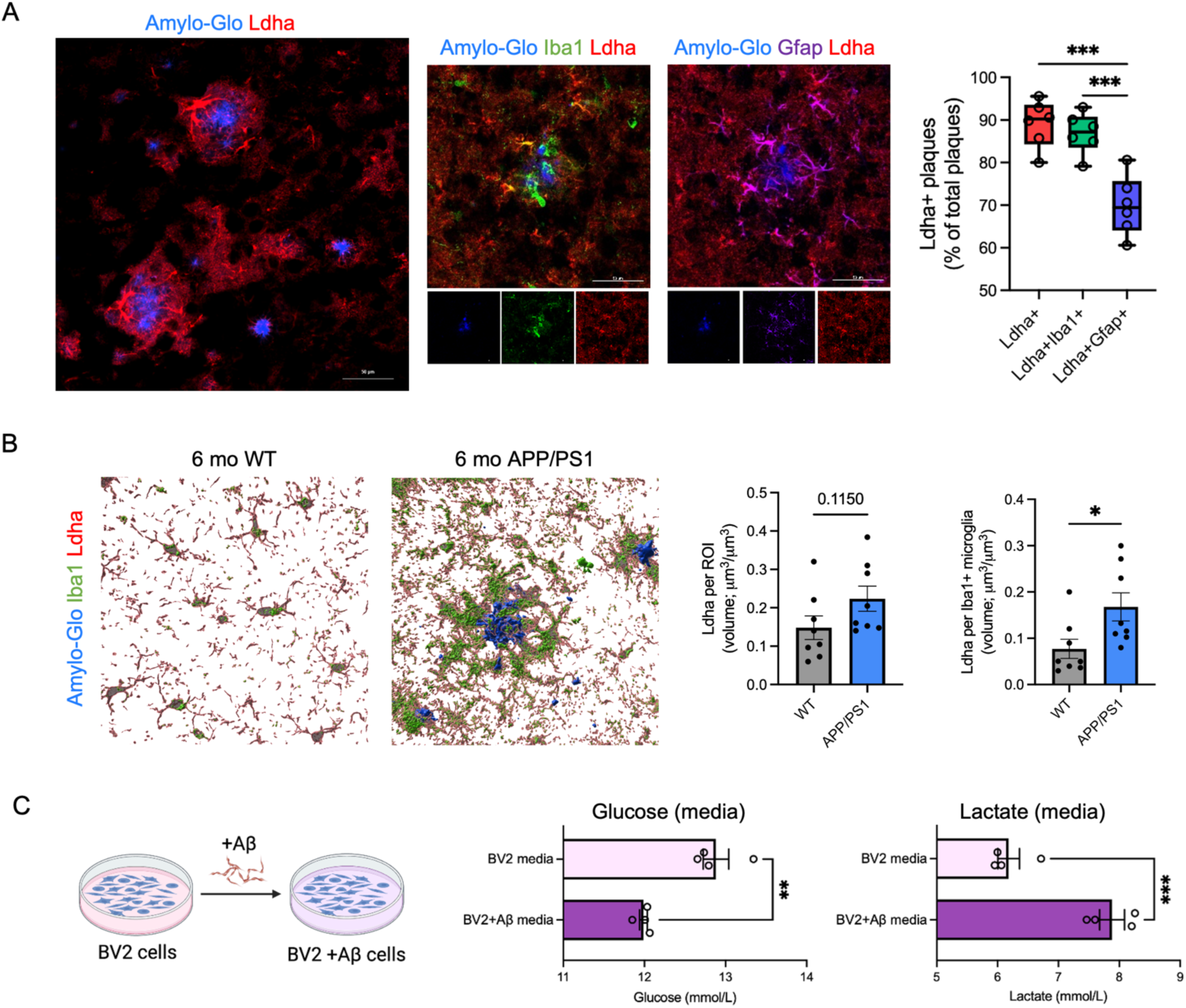
Amyloid pathology is associated with metabolic reprogramming of microglia toward increased lactate production in the APP/PS1 cortex. (A) Ldha, the enzyme necessary to convert pyruvate to lactate, is enriched peri-plaque, where 89.1% of amyloid plaques (amylo-glo) are Ldha+. Iba1+ microglia (86.9%) are more associated with Ldha+ amyloid plaques compared to GFAP+ astrocytes (69.9%) in 6 month APP/PS1 mice. (B) The amount of Ldha found in Iba1+ microglia is increased in 6 month APP/PS1 mice (p<0.05) when compared to WT, despite only a trending increase in total cortical Ldha (p<0.115). (C) BV2 cells, a microglial-like cell, increase production of lactate when stimulated with Aβ42 *in vitro.* Data reported as means ± SEM. n = 4-6 mice/group. Significance determined using 1-way ANOVA with Tukey’s post-hoc corrections for multiple comparisons or unpaired t test. DESeq2 determined DEGs using Partek (p<0.05). Metascape was used for pathway analysis for upregulated genes. ** p<0.01, ***p<0.001

Figure 5: 2-way ANOVA with Tukey’s correction for multiple comparisons; DESeq2 was used to determine differentially expressed genes using Partek Flow Software (p<0.05). Genes with log₂FC > 1 or log₂FC < −1 were selected from this set for pathway analysis using Metascape and Enrichr. SR Plot was used for data visualization.

**Figure 5.**
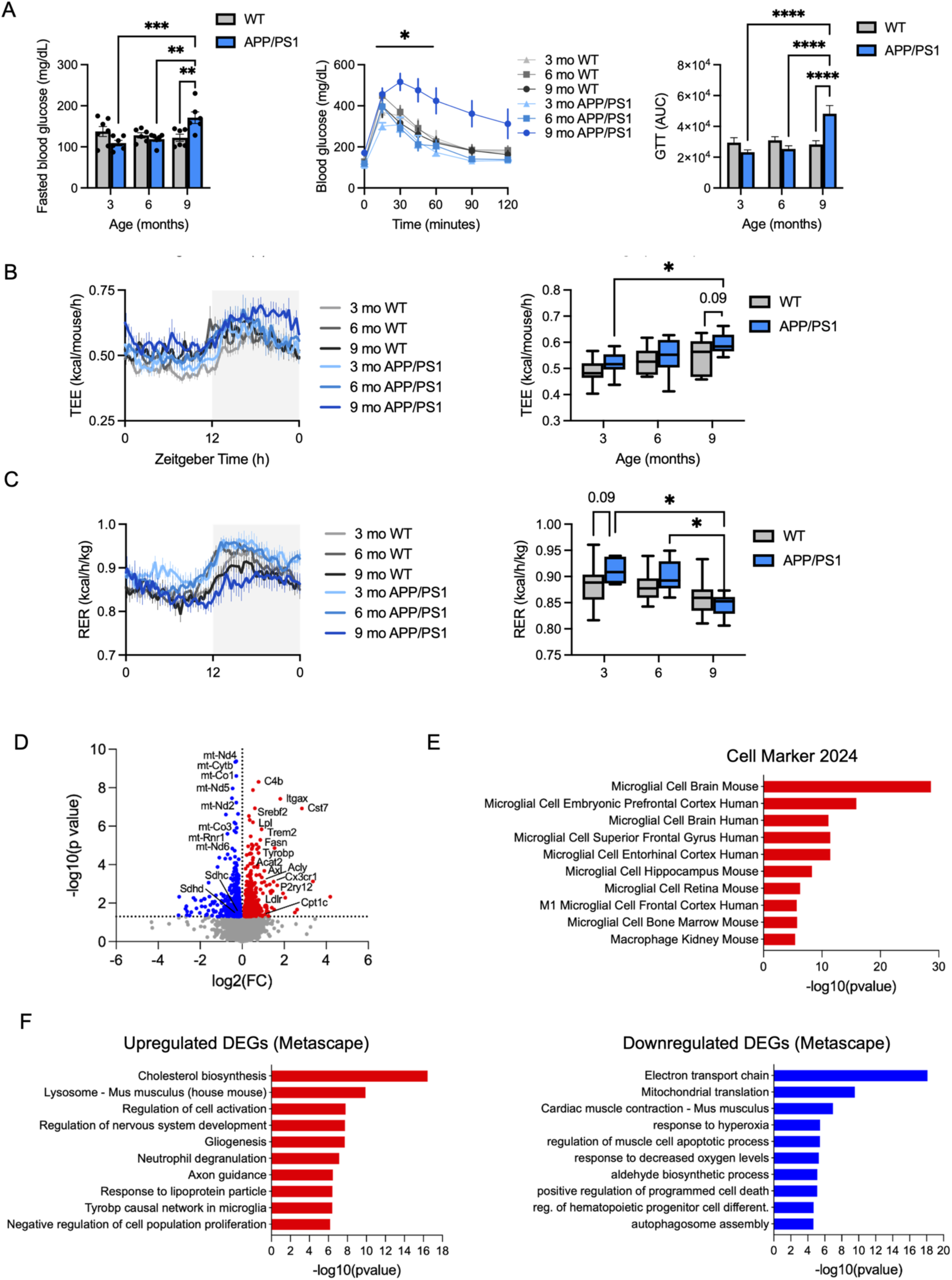
Metabolic dysfunction extends beyond the brain to the whole body, including whole body shifts in lipid metabolism. (A) APP/PS1 mice have elevated fasting blood glucose levels (p <0.01) and are glucose intolerant, as evidenced by a higher peak, longer tail, and increased area under the curve (AUC) (p<0.001) during a GTT. (B) Increases in total energy expenditure (TEE) occurred with age in APP/PS1 mice (p<0.05). (C) At 3 months, there is a trend towards increased carbohydrate utilization by APP/PS1 mice compared to controls (p<0.09). However, by 9 months, APP/PS1 mice had decreased RER, indicative of increased fatty acid oxidation, compared to younger APP/PS1 mice (p<0.05), suggesting a shift in whole body fuel preference. (D) Volcano plot of differentially expressed genes (DEGs) in the cortex of 9 month APP/PS1 mice compared to WT. Genes associated with reactive microglia and lipid metabolism are increased, while mitochondria-related genes are decreased in APP/PS1 mice. (E) Pathway analysis of upregulated DEGs in APP/PS1 mice indicating top 10 pathways of cell types (Cell Marker 2024) enriched for microglial signatures. (F) Pathway analysis (Metascape) shows pathways associated with cholesterol biosynthesis, cell activation, gliogenesis, lipid metabolism, and inflammation are enriched in APP/PS1 mice. DESeq2 determined differentially expressed genes (p<0.05; log₂FC>1 or <−1). Significance determined using 2-way ANOVAs with Dunnett’s or Tukey’s post-hoc corrections for multiple comparisons. *p<0.05, **p<0.01, ***p<0.001, ****p<0.0001

Figure 6: unpaired t-tests, 1-way ANOVA with Dunnett’s or Tukey’s post-hoc corrections; 2-way ANOVA with Tukey’s or Dunnett’s post-hoc corrections for multiple comparisons.

**Figure 6.**
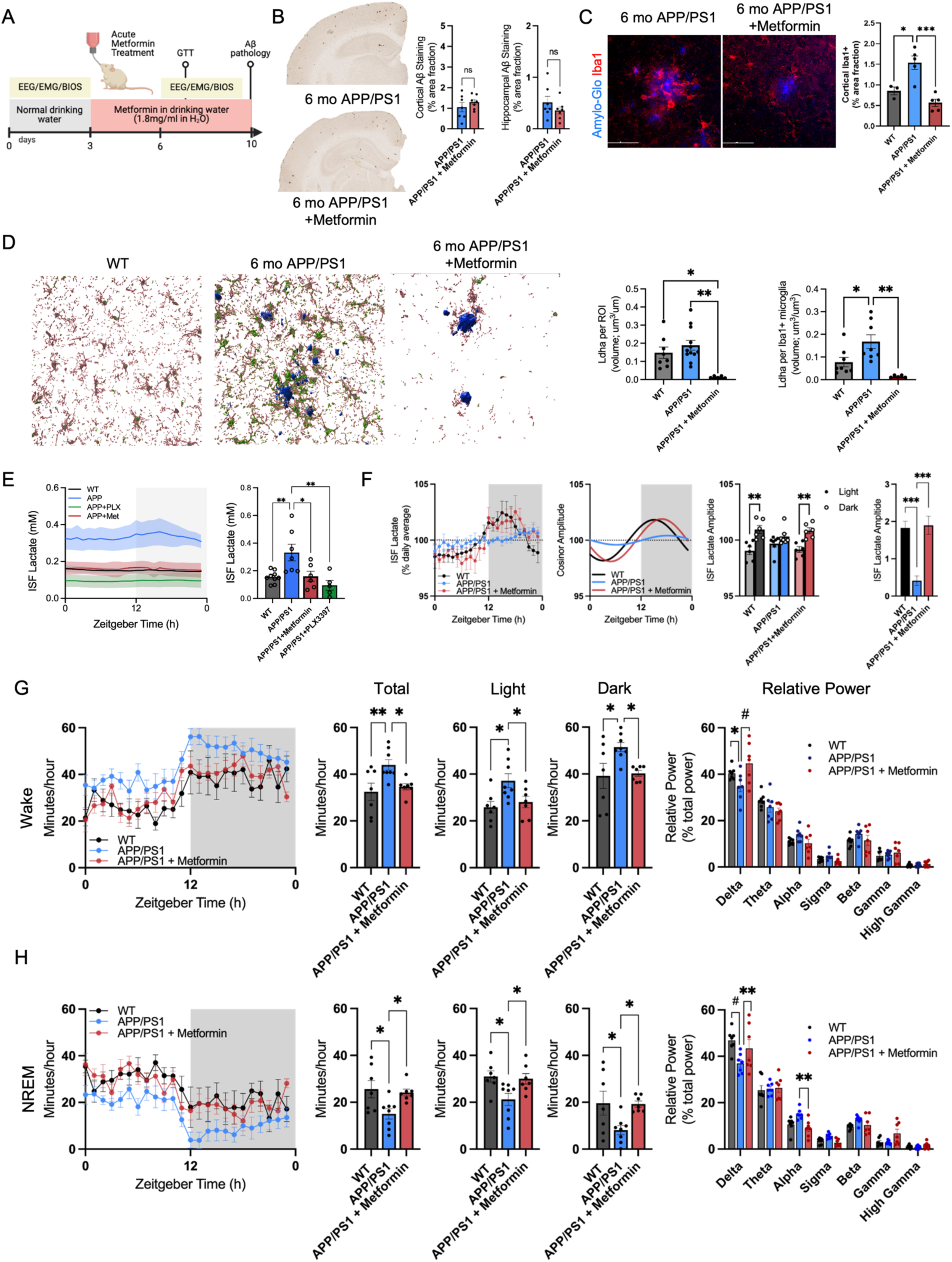
Seven-day metformin treatment reduces microglia, restores ISF lactate dynamics, and rescues delta activity and NREM sleep without affecting plaque burden in 6 month APP/PS1 mice. (A) Experimental design for acute 7-day metformin treatment. (B) Representative images of Aβ deposition in metformin treated and untreated APP/PS1 mice at 6 months. No difference in Aβ deposition between treated and untreated APP/PS1 mice. (C) Representative confocal images of Iba1 and Amylo-glo in the cortex of metformin treated and untreated APP/PS1 mice at 6 months. Iba1+ area fraction is reduced to WT levels following metformin treatment(p<0.001). (D) Representative images via IMARIS reconstruction of Iba1+ microglia (red), Ldha+ (green), and amylo-glo+ amyloid plaques (blue). The total amount of Ldha and the amount of Ldha found in Iba1+ microglia is decreased in metformin treated APP/PS1 mice (p<0.05). (E) While ISF lactate is elevated in 6 month APP/PS1 mice, both metformin treatment and microglial depletion with PLX3397 decrease ISF lactate levels (p<0.05). (F) 6 month APP/PS1 mice lose their ISF lactate light/dark rhythm; however, the rhythm is restored by metformin (p<0.01). Untreated APP/PS1 mice have a decreased cosinor amplitude compared to WT mice (p<0.001), which is restored with metformin (p<0.0001). (G) Metformin treatment restores sleep, by decreasing time spent in wake (p<0.05) in the light (p<0.05) and dark (p<0.05) periods compared to untreated APP/PS1 mice. Deficits in delta activity are rescued with metformin treatment. (H) Metformin treatment rescues NREM sleep in APP/PS1 mice (p<0.05) in the light (p<0.05) and dark periods (p<0.05) compared to untreated mice. Metformin treatment also rescues NREM sleep quality by increasing delta (p<0.01) and decreasing alpha activity power (p<0.01) compared to untreated APP/PS1 mice. Data reported as means ± SEM. n = 4-8 mice/group. Significance determined using unpaired t-tests, Pearson’s R correlation, 2-way ANOVAs with Dunnett’s or Tukey’s correction for multiple comparisons, and 1-way ANOVAs with Sidak’s, Tukey’s, or Dunnett’s post-hoc tests. *p<0.05, **p<0.01, ***p<0.001, # p<0.0001

Figure 7: 1-way ANOVA with Dunnett’s, Sidak’s, or Tukey’s post-hoc correction; 2-way ANOVA with Dunnett’s or Tukey’s post-hoc correction.

**Figure 7.**
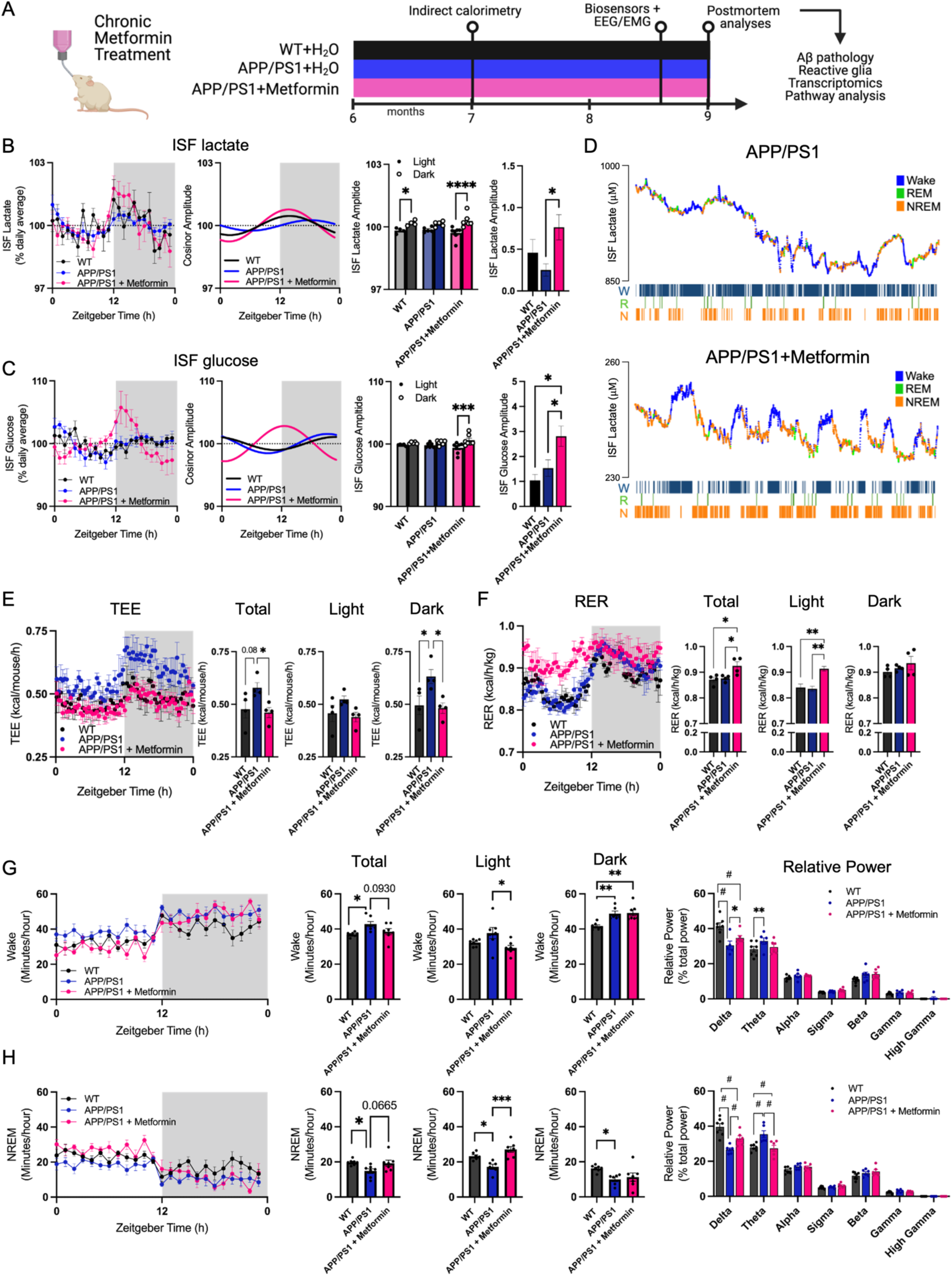
Chronic metformin treatment reverses metabolic dysfunction, restores ISF lactate dynamics, and rescues NREM sleep deficits. (A) Experimental design for 3-month chronic metformin treatment. (B) 9 month APP/PS1 mice lose their ISF lactate light/dark rhythm; however, the rhythm is restored by metformin (p<0.01), with an increase in ISF lactate amplitude (p<0.05). (C) At 9 months, there is an age-related loss in ISF glucose diurnal rhythms. Metformin restores a light/dark ISF glucose rhythm (p<0.001) and increases the amplitude of ISF glucose rhythm (p<0.05). (D) Sample traces of ISF lactate dynamics over the light period (ZT0-ZT12) in 9 month untreated and metformin-treated APP/PS1 mice color coded for time spent in wake (blue), NREM (orange), and REM (green). In untreated APP/PS1 mice, sleep/wake ISF lactate dynamics are lost, which is reverse in metformin-treated APP/PS1 mice. (E) APP/PS1 mice have increased TEE relative to WT mice, but this effect is reversed in metformin-treated mice across the 24-hour day (p<0.05). Effects were most prominent during the dark period (p<0.05). (F) Metformin treatment increases RER across the 24-hour day, but most notably in the light period (p<0.05), highlighting a shift in fuel preference from fatty acid oxidation to carbohydrates. (G) APP/PS1 mice spent more time awake at 9 months of age, but metformin treatment decreases time spent in wake (p<0.05), predominantly in the light period (p<0.05) compared to untreated APP/PS1 mice. Deficits in delta activity are rescued in metformin treated APP/PS1 mice (p<0.05). (H) Metformin treatment restores NREM sleep in APP/PS1 mice, predominantly in the light period (p<0.001). Metformin also rescues NREM sleep quality by increasing delta (p<0.0001) and decreasing theta (p<0.0001) compared to untreated APP/PS1 mice. Data reported as means ± SEM. n = 4-8 mice/group. Significance determined using 2-way ANOVAs with Tukey’s correction for multiple comparisons, and 1-way ANOVAs with Sidak’s, Tukey’s, or Dunnett’s post-hoc tests. *p<0.05, **p<0.01, ***p<0.001, **** p<0.0001, # p<0.0001

Figure 8: 1-way ANOVA with Dunnett’s, Sidak’s, or Tukey’s post-hoc correction; unpaired t-tests.

**Figure 8.**
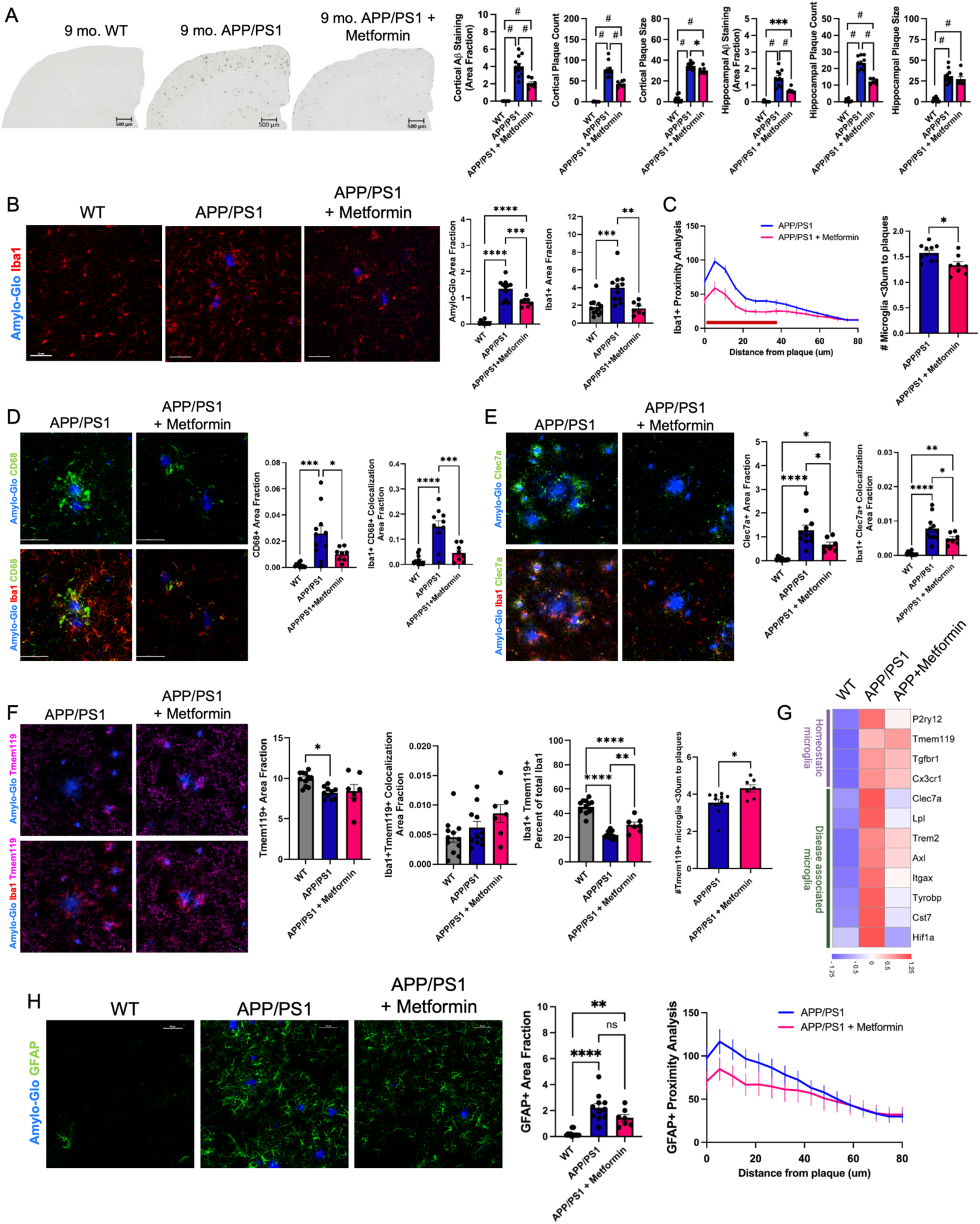
Metformin decreases amyloid pathology and CD68+, Clec7a+ disease reactive microglia, while increasing TMEM119+ microglia near amyloid plaques. (A) Representative images of Aβ deposition in 9 month WT, APP/PS1, and APP/PS1+ metformin treated mice. Metformin treatment reduces Aβ deposition, plaque count, and plaque size in the cortex and hippocampus of APP/PS1 mice compared to untreated controls. (B) Representative images of Iba1+ microglia relative to amyloid plaques (amylo-glo) in the cortex of 9 month WT, APP/PS1, and APP/PS1+metformin treated mice. Metformin reduces amyloid plaques (amylo-glo) and Iba1+ microglia. (C) Proximity analysis demonstrates a reduction in the number of Iba1+ microglia proximal to amyloid plaques (<30µm from plaques). (D) Representative images of Iba1+ and CD68+ microglia relative to amyloid plaques in 9 month APP/PS1 and APP/PS1+metformin treated mice. Metformin reduces CD68+ and Iba1+CD68+ microglia. (E) Representative images of Iba1+ and Clec7a+ microglia relative to amyloid plaques in 9 month APP/PS1 and APP/PS1+metformin treated mice. Metformin reduces Clec7a+ and Iba1+Clec7a+ microglia. (F) Representative images of Iba1+ and Tmem119+ microglia relative to amyloid plaques in 9 month APP/PS1 and APP/PS1+metformin treated mice. There is no difference in Tmem119+ or Iba1+Tmem119+ microglia between untreated and metformin-treated APP/PS1 mice; however, the percent of total Iba1+ microglia that are also Tmem119+ is increased with metformin treatment. Metformin treatment also increases the amount of Tmem119+ microglia that are proximal (<30um) to amyloid plaques. (G) Heatmap shows decreased expression for both homeostatic and disease associated microglial genes in metformin treated APP/PS1 mice compared to APP/PS1 mice. (H) Representative images of GFAP+ astrocytes relative to amyloid plaques in the cortex of 9 month WT, APP/PS1, and APP/PS1+metformin treated mice. Metformin does not affect the amount of GFAP+ reactivity. Proximity analysis shows that untreated and metformin-treated APP/PS1 mice have the same number of GFAP+ astrocytes both proximal and distal to amyloid plaques. Data reported as means ± SEM. n = 8-11 mice/group. Significance determined using unpaired t-tests and 1-way ANOVAs with Dunnett’s post-hoc tests. *p<0.05, **p<0.01, ***p<0.001, **** p<0.0001, #p<0.0001

Figure 9: DESeq2 was used to determine differentially expressed genes using Partek Flow Software (p<0.05). Genes with log₂FC > 1 or log₂FC < −1 were selected from this set for pathway analysis using Metascape and Enrichr. SR Plot was used for data visualization.

**Figure 9.**
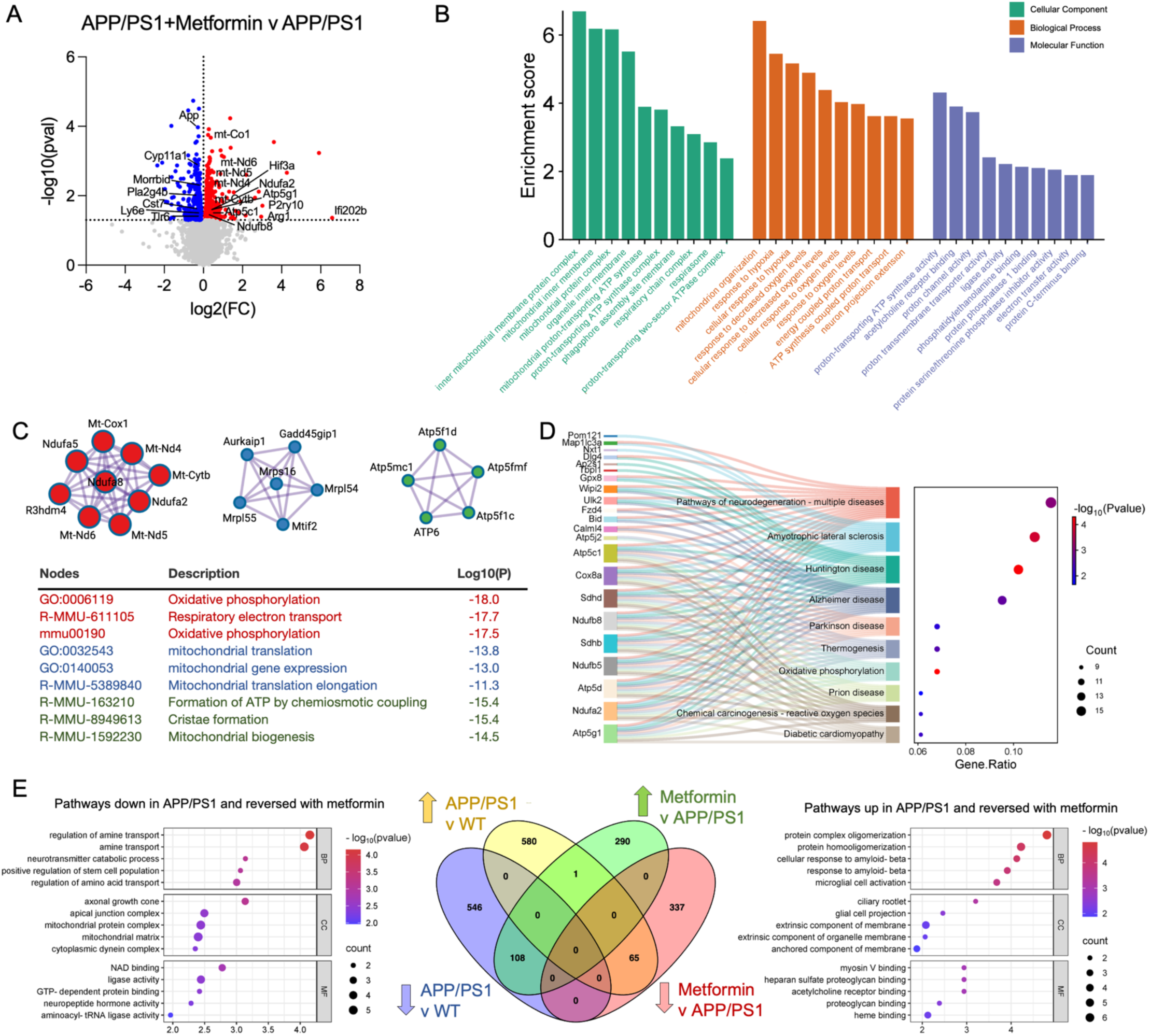
Pathway analysis suggests metformin reduces Aβ-related pathology, reactive microglia, and mitochondrial dysfunction. (A) Volcano plot of DEGS in cortex of 9 month metformin-treated APP/PS1 mice compared to untreated APP/PS1 mice. Mitochondrial genes and genes associated with glucose metabolism are upregulated, while genes associated with inflammation, cell death, and Aβ are downregulated. (B) GO Pathway analysis from Metascape shows pathways enriched for mitochondria, oxidative generation, and ATP generation are enriched in metformin treated APP/PS1 mice. (C) 3 gene clusters, or nodes, associated with oxidative phosphorylation, mitochondrial gene expression, and mitochondrial biogenesis are associated with the effects in metformin treated mice (Metascape). (D) Sankey Dot Plot highlighting enriched KEGG pathways following metformin included pathways associated with AD and neurodegenerative disease. (E) Venn diagram of genes up or down regulated in APP/PS1 mice v WT or up or downregulated in metformin treated APP/PS1 mice compared to untreated APP/PS1 mice. Pathway analysis was performed on DEGS that were 1) downregulated in APP/PS1 mice and upregulated with metformin or 2) upregulated in APP/PS1 mice and downregulated with metformin. GO terms that were upregulated included biological processes (BP), cellular components (CC), or molecular functions (MF) associated with neuronal and mitochondrial function. GO terms that were downregulated included BP, CC, or MF associated with Aβ pathology, protein aggregation, and reactive microglia. n=4-6 mice/group. DESeq2 determined differentially expressed genes (p<0.05; log₂FC>1 or <−1). Metascape and Enrichr were used for pathway analysis based on sets of up or downregulated genes. Metascape and SR Plot was used for data visualization.

## Results

### NREM sleep quantity and quality change with the emergence of amyloid plaques

To explore how metabolism, sleep, and Aβ interrelate, we used cortical EEG/EMG recordings coupled with intrahippocampal biosensors detecting fluctuations in ISF lactate and ISF glucose to quantify how sleep macro- and micro-architecture changed relative to hippocampal metabolism in 3- (pre-plaque), 6- (early amyloid plaque formation), and 9- (established plaque pathology) month old APP/PS1 and WT mice (Figure 1A-B). Specifically, we quantified both sleep time (wake, NREM, REM quantity) and relative power (sleep quality) across the circadian day. At 3 months, there were no differences in the sleep profiles of APP/PS1 and WT mice (Fig. 1C). At 6 months when amyloid plaques begin to form, APP/PS1 mice spend more time awake and less time in NREM sleep compared to age-matched WT mice (Fig 1D; p<0.05). No changes in REM sleep were observed at any time point (Fig 1C-E). Power spectral analysis revealed that 6-month APP/PS1 mice have decreased delta power during wake and NREM (p<0.0001), as well as increased alpha power during NREM (p<0.05). These changes in sleep quantity and sleep quality were similar at 9 months in APP/PS1 mice (Fig 1E-F; p<0.001), suggesting that alterations in sleep macro- and micro-architecture emerge with the onset of amyloid plaque pathology and are subsequently maintained despite increasing plaque burden. Importantly, while 6- and 9-month-old APP/PS1 mice show increased time in wake (p<0.05) and decreased time in NREM (p<0.05) compared to 3 month old APP/PS1 mice, 9 month old WT mice show the opposite effect, spending more time spent in NREM and less time in wake (Fig 1F, p<0.05). This demonstrates NREM loss is pathology-dependent, not age-related. Moreover, the observed decrease in delta power is also amyloid-dependent, as 6- and 9-month-old WT mice do not have changes in relative power compared to 3 month WT mice (Fig 1H). Since the APP/PS1 phenotype suggests reduced sleep drive, poor sleep quality, and increased sleep fragmentation, we quantified bout length across sleep/wake states. We found a reduction in bout length during NREM in APP/PS1 mice, confirming Aβ-related pathology, not age, causes sleep fragmentation (Fig 1G; p<0.0001). Together, these changes suggest Aβ pathology increases time awake, impairs delta activity (67), decreases the amount and quality of delta-rich NREM sleep, and causes alpha intrusions during NREM sleep, a marker of insomnia and sleep fragmentation (17, 68), but seems to spare REM sleep.

### Hippocampal ISF lactate is elevated and uncoupled from sleep/wake states in APP/PS1 mice

Next, we explored the relationship between metabolism and sleep in APP/PS1 mice. To do this, we defined how interstitial fluid (ISF) levels of lactate and glucose in the hippocampus fluctuate over the 24-hour day and relative to sleep/wake bouts using a combined EEG/EMG and biosensor approach (Fig 2). We found that ISF lactate, not ISF glucose, fluctuates with sleep/wake states (Fig 2 & Suppl. Fig. 1). Sample traces of ISF lactate dynamics were color coded for wake (blue), NREM (orange), and REM (green) bouts over the light period (ZT0-ZT12; Fig 2A). In 3 month WT mice, ISF lactate rises with wake (blue) and drops as mice transition to NREM sleep (orange). ISF lactate levels remain low as mice oscillate between NREM (orange) and REM (green) sleep. In APP/PS1 mice, ISF lactate fluctuations were less associated with sleep/wake states as early as 3 months and became increasingly uncoupled from 6-9 months (Fig. 2A). In vivo biosensor recordings showed that absolute ISF lactate concentrations (mmol/L; mM) in 6 month APP/PS1 mice were nearly double the levels of age-matched WT controls (Fig. 2B, p< 0.05). At 6 months of age, ISF lactate declined rapidly in WT mice during transitions from wake to NREM sleep but the levels remained elevated in APP/PS1 mice (Fig. 2C). Thus, ISF lactate levels were higher during wake than NREM sleep in WT mice, whereas ISF fluctuations with sleep/wake states were absent in APP/PS1 mice (Fig. 2D). Together, this suggests that both the absolute levels and the associated sleep/wake dynamics associated are altered in APP/PS1 mice.

Young WT mice have robust diurnal rhythms in both ISF lactate and glucose, where metabolites peak during the dark or active period (Fig 2; p<0.001, Suppl. Table 2A,B; Suppl. Fig 1) (37, 38, 41, 69, 70). Amyloid plaques, on the other hand, negatively impact rhythms in ISF lactate (Fig 2E-F), but not ISF glucose (Suppl. Fig 1). APP/PS1 mice exhibit a diurnal rhythm in ISF lactate at 3 months of age; however, the amplitude is already reduced and eventually lost by 6 months (Fig 2A,E,F, C. Suppl. Table 2A). Despite a reduced amplitude, diurnal rhythms in ISF lactate persisted at 9 months in WT mice, suggesting changes in lactate rhythms were due to Aβ pathology, not age. In contrast, we found robust light-dark fluctuations in ISF glucose in both APP/PS1 and WT mice through 6 months despite lower amplitudes with age (Suppl. Fig 1B-C; p<0.01, Suppl. Table 2B). Both APP/PS1 and WT mice lose light/dark fluctuations in ISF glucose at 9 months (Suppl. Fig 1B-C, Suppl. Table 2B), suggesting changes in ISF glucose rhythms are sensitive to age and change independent of ISF lactate rhythms. Together, this suggests that amyloid plaques specifically impact ISF lactate dynamics, rather than affecting all aspects of glucose metabolism and metabolic rhythms uniformly.

### Increased ISF lactate is sufficient to drive sleep loss independent of amyloid plaques

To determine whether lactate plays a more causal role in regulating sleep/wake states rather than functioning solely as a biomarker, we injected 3 month WT mice with 2g/kg lactate or saline (ip; ZT4) and investigated its effects on ISF lactate dynamics, sleep/wake architecture, and cortical excitability using spectral decomposition. Here, we found a single injection of lactate raises ISF lactate levels by ∼35% (Fig 3A), which is sufficient to stimulate wake and decrease time spent in NREM and REM sleep compared to saline injected controls (Fig 3B, p<0.01). Next, we used spectral decomposition with the fitting oscillations and one over f (FOOOF) algorithm to separate periodic activity from the aperiodic component (60, 71). This allows us to define alterations in background neuronal excitability (e.g. aperiodic component) and oscillatory activity (e.g. periodic component). Here, we found that lactate injections decreased the exponent and offset (Fig 3C, p<0.05) with a trend towards decreased knee frequency (Fig 3C, p<0.0735) during wake. Together, these findings suggest that elevated lactate alters cortical network dynamics, shifting the excitation/inhibition balance toward excitation. Elevated ISF lactate was associated with the emergence of independent oscillatory spectral peaks across delta, theta, and gamma frequencies (Suppl. Fig 2A–C), reflecting increased local excitability and reduced whole brain network synchrony. This fragmentation of oscillatory activity undermines the delta-dominated coordination necessary for stable NREM sleep. Therefore, elevations in ISF lactate shift the brain towards increased excitability and compromise slow cortical dynamics and network integration necessary for NREM sleep.

To further establish the relationship between lactate and excitability, we implanted hippocampal ISF lactate and ISF glutamate biosensors in 3-month-old WT mice and explored their temporal relationship use in cross-correlation analysis (40) (Fig. 3D). ISF lactate and ISF glutamate were temporally coupled during both wake and NREM sleep, with peak correlations occurring at zero lag. This means that when ISF lactate is elevated, so is ISF glutamate. However, the strength of this coupling differed by vigilance state, with a stronger cross-correlation during wake (r = 0.5639) compared to NREM sleep (r = 0.1903). These findings indicate that ISF lactate and ISF glutamate fluctuate together, with a more robust coupling during wake than during NREM sleep, consistent with stronger excitatory-metabolic coupling during wake. Taken together, this demonstrates that elevated ISF lactate disrupt NREM sleep by promoting cortical excitability and weakening network synchrony.

### Lactate production is increased in the microglial rich microenvironment surrounding amyloid plaques

Next, we performed immunostaining for lactate dehydrogenase A (Ldha), the rate limiting enzyme necessary to convert pyruvate to lactate, to explore whether APP/PS1 brains exhibit increased Ldha expression consistent with elevated lactate production (Fig 4A) (4). We found that Ldha staining was enriched surrounding amyloid plaques (amylo-glo+), where approximately 89.1% of amyloid plaques were Ldha+. This suggests the microenvironment surrounding plaques becomes increasingly glycolytic, stimulating lactate production. Because reactive microglia and astrocytes occupy the plaque microenvironment, we next asked if Iba1+ microglia or GFAP+ astrocytes were more associated with Ldha+ plaques (Fig 4A-B). We found that approximately 86.9% of Ldha+ amyloid plaques were associated with Iba1+ microglia compared to only 69.9% associated with GFAP+ astrocytes, suggesting microglia may be responsible for this glycolytic shift and increased lactate production. We previously developed an IMARIS-based approach to assess Ldha load in the whole brain as well as Iba1+ microglia (4). We found the amount of Ldha present in Iba1+ microglia is increased in 6 month APP/PS1 mice (Fig 4B, p<0.05) when compared to WT, despite only a trending increase in total cortical Ldha (Fig 4B, p<0.115). To determine whether microglia increase lactate production in response to Aβ, we stimulated microglial-like BV2 cells with Aβ42 and quantified glucose and lactate levels in the media. We found BV2 cells increase lactate release and glucose consumption when stimulated with Aβ42 (Fig 4C; p<0.001). Together, these findings suggest that microglia undergo a glycolytic shift and contribute to the lactate-rich, peri-plaque microenvironment *in vivo*.

### Metabolic reprogramming extends systemically in APP/PS1 mice

To determine whether metabolic reprogramming extends beyond the brain, we assessed whole-body glucose handling and fuel utilization using glucose tolerance tests and indirect calorimetry (Fig 5A-C). At 9 months, APP/PS1 mice exhibited elevated fasting glucose, higher peak glucose following challenge, and delayed glucose clearance, consistent with peripheral glucose intolerance, whereas aging alone did not impair glucose tolerance in WT mice (Fig. 5A; p<0.05).

Given the changes in glucose tolerance, we used indirect calorimetry to understand how pathology and age influence total energy expenditure (TEE) and fuel utilization (respiratory exchange ratio; RER) across the 24-hour day (Fig 5B-C). First, we quantified TEE, a metric of an animal’s daily energy use, relative to age and pathology. We found that age had a greater impact on TEE than Aβ pathology alone. At 9 months, APP/PS1 mice showed increased TEE across the 24-hour day compared to 3 month APP/PS1 (Fig. 5B; *p*<0.05), with only a trend towards increased TEE in 9 month APP/PS1 mice compared to age-matched WTs (Fig. 5B; =0.09). Despite these increases, diurnal energy expenditure rhythms remained intact, as confirmed by JTK analysis (Suppl. Table 1). To determine whether this was linked to age-related weight gain (Suppl. Fig. 3A; *p*<0.0001, *p*<0.05), we examined body weight correlations with TEE. WT mice showed a strong positive correlation (Suppl. Fig. 3D; *p*<0.0001), whereas this relationship was absent in APP/PS1 mice, suggesting that increased energy expenditure is not solely due to increased body weight.

Next, we explored how the respiratory exchange ratio (RER), a measure of fuel preference, changed as a function of pathology and age. Respiratory exchange ratio (RER) values closer to 1 indicate carbohydrate or glucose metabolism while values closer to 0.7 suggest increased fatty acid oxidation (FAO). At 3 months, APP/PS1 mice had a trending increase in carbohydrate utilization compared to age-matched WTs (Fig 5C, *p=*0.09). However, this phenotype reversed with increased pathology. In 9 month APP/PS1 mice, RER was decreased across the 24 hour period compared to 3- and 6-month-old APP/PS1 mice (Fig 5C; p<0.05), despite an intact diurnal rhythm for RER (Suppl. Table 1). This suggests APP/PS1 mice display a preference for FAO with increased Aβ pathology, despite a consistent lean chow, carbohydrate rich diet. We explored whether this was due to age-related changes in body weight or food intake (Suppl. Figure 3A-B). WT mice show a negative correlation between body weight and RER likely due to age-related increases in adiposity (Suppl. Fig 3C; p<0.01), suggesting shifts in fuel utilization are driven by changes in body composition. However, this relationship was absent in APP/PS1 mice (Suppl. Fig 3C, p=0.6586). These changes also occurred independent of any changes in food intake (Suppl. Fig 3B), indicating mice with amyloid pathology show fundamental shifts in whole body fuel utilization, first with increased carbohydrates or glucose utilization followed by a pathology-dependent shift towards a preference for lipids. Together, these findings suggest that Aβ pathology induces systemic metabolic reprogramming characterized by impaired glucose handling and changes in fuel preference, independent of diet, body weight, or total energy expenditure.

Next, we performed bulk RNA sequencing of 9-month APP/PS1 and WT cortex to determine whether transcriptional changes support a metabolic and immune state consistent with excess lactate production and whole body shifts in fuel preference (Fig 5D-F). Although these data were generated from bulk RNA sequencing and cannot be definitively assigned to specific cell types, we found differentially expressed genes (DEGs) associated with reactive microglia (*Itgax, Csf7, Trem2, Lpl, Tyrobp, Clec7a, Axl, Cx3cr1*) and lipid metabolism (*Srebf1, Srebf2, Lpl, Fasn, Hmgcs1, Npc2, Cpt1c, Acat2, Acly)* were increased, while genes associated with mitochondria and oxidative phosphorylation (*mt-Nd4, mt-Cytb, mt-Co1, mt-Nd5, mt-Nd2, mt-Co2, mt-Rnr1, mt-Nd6, Sdhc, Sdhd*) were decreased in APP/PS1 mice (Fig. 5D; p<0.05). Downregulation of mitochondrial genes suggests alterations in complex I (*mt-Nd2, mt-Nd4, mt-Nd5, mt-Nd6*), complex II (*Sdhc, Sdhd*), complex III (*mt-Cytb*), and complex IV (*mt-Co1, mt-Co2*), which not only leads to changes in ATP production and energy balance but also creates a metabolic environment that favors glycolysis and lactate production. Although bulk RNA sequencing does not allow assignment of transcriptional changes to specific cell types, many of the most highly upregulated DEGs are well-established microglia-enriched and DAM-associated transcripts (e.g., *Trem2, Tyrobp, Clec7a, Itgax, Lpl, Cx3cr1*), suggesting that reactive microglial are a dominant transcriptional signature in the dataset. Consistent with these findings, we performed pathway analysis on upregulated DEGs in APP/PS1 mice and found that the top 10 pathways for identifying cell types (Cell Marker 2024) were all enriched for microglial signatures (Figure 5E)(72–74). Using Metascape(75), pathway analysis of upregulated genes in APP/PS1 mice revealed the strongest enrichment for microglial-immune and metabolic programs, including lysosomal pathways, TYROBP signaling, cell activation, and cholesterol biosynthesis. More modest enrichment was observed for pathways related to synapse organization, axon guidance, gliogenesis, and circuit-level organization (Fig 5F). Downregulated pathways in APP/PS1 mice were most strongly enriched for mitochondrial and bioenergetic processes, including the electron transport chain and mitochondrial translation. Less strongly enriched downregulated pathways included oxygen-sensing and stress-response programs, followed by pathways related to apoptotic regulation, hematopoietic differentiation, and autophagosome assembly (Fig 5F). Collectively, these transcriptional changes reveal a strong immunometabolic signature associated with reactive microglia, impaired oxidative capacity and altered fuel handling, providing a mechanistic framework linking elevated lactate to reactive microglia, disrupted cortical network function, and NREM sleep loss.

### Short term metformin treatment depletes microglia, reverses metabolic deficits, and restores ISF lactate dynamics in APP/PS1 mice

Since both brain and whole body changes in metabolism were observed in APP/PS1 mice, we performed acute and chronic treatments with metformin to test whether the metabolic reprogramming was reversible and whether restoring metabolic homeostasis could, in turn, rescue sleep (Fig 6). Metformin is a first-line, anti-diabetic and anti-aging drug widely used to restore metabolic homeostasis, improve age-associated metabolic dysfunction, and reduce AD-related pathology (76–81). We used an acute (7 day) and chronic (3 months) paradigms to see if metformin could rescue lactate dynamics and NREM sleep, with or without changing plaque load.

First, we performed a 7-day metformin treatment in 6-month APP/PS1 mice to determine whether targeting metabolism was sufficient to restore ISF lactate dynamics and rescue NREM sleep (Fig 6A). Given the short duration, we did not expect any change in plaque load. As expected, there was no change in Aβ deposition with a 7-day metformin treatment (Fig 6B). We also performed *in vivo* microdialysis experiments in 3 month APP/PS1 mice to determine if a single dose of metformin can acutely modulate ISF Aβ levels to rule out whether effects are related to soluble Aβ instead of insoluble Aβ aggregated in amyloid plaques (Suppl. Fig 6). Acute metformin treatment did not alter ISF Aβ levels in 3 month APP/PS1 mice (Suppl. Fig 6). Despite no observed change in ISF Aβ or amyloid plaques, there was a 67% reduction in Iba1+ microglia with 7-day metformin (Fig 6C; p<0.001). This coincided with a total reduction in Ldha (Fig 6D, p<0.05) as well as a decrease in the amount of Ldha found in remaining Iba1+ microglia (Fig 6D, p<0.01). We then used in vivo ISF lactate biosensors to show ISF lactate is elevated in 6 month APP/PS1 mice compared to age-matched WT mice (Fig 6E, p<0.01), and metformin treatment reduced ISF lactate to similar levels as 6 month APP/PS1 mice treated with PLX3397, a CSF1R inhibitor used to deplete microglia (Fig 6E, p<0.01). Like metformin, PLX3397 did not reduce amyloid plaque burden but did reduce Iba1+ microglia by 82% (Suppl. Fig 5A), reduced Ldha by 54% (Suppl. Fig 5B), and restored sleep/wake fluctuations in ISF lactate (Suppl. Fig 5B). Next, we explored whether metformin treatment impacted glucose homeostasis in the brain and whole body (Fig 6F & Suppl. Fig 4). Peripheral glucose tolerance was improved as demonstrated by a lower blood glucose peak when compared to untreated 6-month APP/PS1 mice (Suppl. Fig 4; p<0.05), suggesting increased glucose utilization. Short-term metformin treatment also improved cerebral metabolism by restoring ISF lactate and glucose dynamics, independent of changes in amyloid plaques (Fig 6F & Suppl. Fig 4C). At 6 months, APP/PS1 mice lose diurnal fluctuations in ISF lactate across the 24-hour day (Fig 2), yet treatment with metformin reversed this phenotype, with lactate again peaking during the dark period and dropping during the light period, similar to age-matched WT mice (Fig 6F; p<0.01). Cosinor and JTK analysis also showed the amplitude of the ISF lactate rhythm was restored to WT levels (Fig. 6F; p<0.001, Suppl. Table 3). Across all groups, diurnal rhythms in ISF glucose were maintained with glucose peaking during the dark period and dropping during the light period (Suppl. Fig 4C; p<0.05). Interestingly, cosinor analysis demonstrated that the amplitude of ISF glucose rhythm in metformin treated mice was more robust than 6 month WT mice (Suppl. Fig 4C, p<0.05), resembling rhythms found in 3 month mice (Fig 2). Together, these results demonstrate that improving whole body metabolism with metformin can restore ISF lactate dynamics, reduce ISF lactate, and decrease Iba1+ microglia, without reducing amyloid burden.

### Acute metformin rescues plaque-dependent deficits in NREM sleep quantity and quality despite no change in Aβ deposition

Since we established that ISF lactate can regulate NREM sleep, we next asked if 7-day metformin treatment could rescue sleep macro- and micro-architecture. As described above, 6-month APP/PS1 mice spend more time in wake and less time in NREM sleep across the light and dark periods as compared to WT mice (Fig 6G-H; p<0.05). Metformin treatment decreased total time spent in wake and increased time spent in NREM sleep (Fig 6G-H; p<0.05). These data were consistent with microglia depletion studies that showed PLX3397 treatment decreased time spent in wake and increased time spent in sleep (Suppl. Fig 5C-D; p<0.05)(54). Further, we found metformin treatment normalized delta power deficits across wake, NREM, and REM sleep in APP/PS1 mice (Fig 6G-H; p<0.01 and Suppl. Fig 7; p<0.01). Metformin treatment also reduced alpha intrusions during NREM sleep (Fig 6H; p<0.01), which are present in untreated APP/PS1 mice (Fig. 1). Together, these data show metformin increases delta-dependent homeostatic sleep drive (67), increases the quantity and quality of NREM sleep, and reduces alpha intrusions during NREM sleep, a marker of sleep fragmentation. This further suggests that metabolic flexibility can be targeted to restore sleep, independent of changing amyloid plaque load but potentially through modulating disease reactive microglia.

### Chronic metformin restores metabolic homeostasis and NREM sleep

Next, we explored whether a chronic, 3-month metformin treatment impacts metabolism, sleep, and Aβ-related pathology (Fig 7A). 9-month APP/PS1 mice lose their diurnal rhythms in ISF lactate and ISF glucose, but metformin treatment restores the light-dark fluctuation in both ISF lactate and ISF glucose (Fig 7B-C; p<0.001). The amplitude of ISF lactate and ISF glucose rhythms are increased by metformin treatment (Fig 7B-C; p<0.05) when compared to untreated APP/PS1 mice and potentiated when compared to WT mice. Metformin treatment also decreased TEE (Fig 7E, p<0.05) and increased total RER (Fig 7F; p<0.05), which was driven by RER elevations during the light phase (Fig 7F; p<0.01). This suggests that metformin changes fuel preference, by increasing carbohydrate or glucose utilization and decreasing lipid metabolism. Reductions in oxygen consumption (VO2; Suppl. Fig 8A, p<0.05), but not VCO2, underlie changes in TEE and RER (Suppl. Fig 8). This could be due to less FAO compared to glucose oxidation, since FAO consumes more oxygen (82). Together, this shows that metformin treatment shifts fuel utilization towards carbohydrate utilization and restores diurnal fluctuations in ISF lactate and ISF glucose, reversing metabolic reprogramming and restoring metabolic flexibility in APP/PS1 mice.

Next, we explored how these shifts in metabolism are related to sleep quality and quantity. Like the acute metformin treatment, we found that chronic metformin treatment rescued NREM sleep, specifically in the light period (Fig 7G-H; p<0.001). While the total amount of NREM sleep was trending towards an increase over the 24-hour day (Fig 7G-H; p<0.06), there was a significant reduction in time spent awake (Fig 7G, p<0.05) and an increase in time spent in NREM (Fig 7H; p<0.001) during the light period when mice should be asleep. This also corresponded with an increase in bout length (Suppl. Fig 9; p<0.05), suggesting more consolidated NREM sleep. No change in REM sleep was observed with either Aβ pathology or metformin treatment (Suppl. Fig 9). Power spectral analysis also revealed metformin increased delta activity during wake and NREM (Fig 7G-H; p<0.05). This suggests an increase in consolidated NREM sleep, or NREM sleep quality, concurrent with a restoration of the homeostatic sleep drive. Together, this demonstrates that targeting metabolic dysfunction with metformin not only increases NREM sleep but also restores NREM sleep quality.

### Chronic metformin selectively reduces microglia and amyloid plaques

Given the improvements in metabolism and sleep observed with metformin, we performed postmortem analyses to assess changes in Aβ pathology and neuroinflammation (Fig 8). Aβ deposition (HJ4.3) and amyloid plaque burden (amylo-glo) are increased in 9 month APP/PS1 mice compared to WT mice in the cortex and hippocampus (Fig 8A-B), but metformin treatment reduced Aβ deposition and plaque load. Cortical Aβ deposition and amyloid plaques were reduced by 49.1% and 37.4%, respectively (Fig 8A, p<0.001), while hippocampal Aβ deposition was reduced by 53.6% (Fig 8A, p<0.001). These reductions were driven largely by changes in the number of Aβ plaques (Fig 8A, p<0.0001), but a reduction in plaque size was also observed in cortex (Fig 8A, p<0.05). This demonstrates that chronic metformin treatment significantly reduces amyloid pathology.

Since reactive microglia and astrocytes accompany amyloid plaques, we next asked if there were any changes in Iba1+ microglia, a marker of total microglia, as well as disease reactive (Cd68+ or Clec7a+) or homeostatic (Tmem119+) microglia (Fig 8B-G). We found that metformin treatment reduced total Iba1+ microglia within the cortex by 51.1% (Fig 8B; p<0.0001). Next, we performed proximity analysis to investigate whether metformin reduced plaque-associated microglia (Fig 8C) and found a 15.6% reduction in Iba1+ microglia within 30µm of plaques (Fig 8C; p<0.05). Importantly, the reduction in microglia was not solely due to a reduction in total plaque number but also reflected a decrease in the number of microglia associated with each plaque (Suppl. Fig 11A-B; p<0.05). To determine what microglial subtypes were affected by metformin treatment, we immunostained with Cd68 and Clec7a, markers of peri-plaque, disease responsive microglia, and Tmem119, a marker of homeostatic microglia (Fig 8D-F). We found reductions in both Cd68+ microglia (Fig 8D, p<0.05) and Clec7a+ microglia (Fig 8E, p<0.05). As microglia shift from homeostatic microglia to DAMs, there typically is a loss in Tmem119+ microglia (Fig 8F, p<0.05), which occurred in APP/PS1 mice relative to WT controls (Fig 8F, p<0.05). While metformin treatment did not increase the total amount of TMEM119+ microglia, it did increase the proportion of Tmem119+ microglia (Fig 8F, p<0.01) and increase in the percentage of Tmem119+ microglia in the peri-plaque milieu (Fig 8F, p<0.05). Together, this demonstrates that metformin causes an overall reduction in microglia which appears to be driven by a preferential reduction in disease-associated microglia while promoting a homeostatic microglia profile. Transcriptomics confirmed microglial-related genes in metformin-treated APP/PS1 mice were reduced compared to untreated APP/PS1 mice, with a notable reduction in *Clec7a, LpL, and Hif1a,* a master regulator of glycolysis, and an increase in *Tmem119,* a marker of homeostatic microglia (Fig 8G). Since GFAP+ astrocytes are also increased in areas surrounding amyloid plaques in APP/PS1 mice, we explored whether metformin treatment impacted the amount of reactive astrocytes. Contrary to the microglial effects and consistent with our transcriptomic analysis, metformin did not change the amount of GFAP+ astrocytes in treated mice, nor did metformin reduce the amount of plaque associated astrocytes (Fig 8H). Together, this suggests that metformin treatment not only reduces Aβ deposition and amyloid plaques, but selectively reduces total microglia, reactive microglia, and plaque-associated microglia while sparing astrocytes.

### Pathway analysis shows that metformin improves metabolism, reduces Aβ-related pathology, and reduces reactive microglia

Given the improvements in sleep and metabolism with chronic metformin treatment, we performed bulk transcriptomic analysis on the cortex of metformin treated and untreated APP/PS1 and WT mice (Fig 9). Metformin treatment in 9-month-old APP/PS1 mice upregulated genes associated with mitochondrial function and glucose metabolism (*mt-Co1, mt-Nd6, mt-Nd5, mt-Nd4, mt-Cytb, Ndufa2, Ndufb8, Hif3a, Atp5c1*) while reducing inflammatory (*Morrbid, Pla2g4b, Ly63, Tlr6*) and amyloid-related genes (*App*; Fig 9A, p<0.05). Gene Ontology (GO) analysis showed enrichment for pathways related to mitochondria and ATP generation (Fig 9B; p<0.05). Cellular Component GO terms suggest increased mitochondrial structural integrity, mitochondrial biogenesis, oxidative phosphorylation, and ATP generation with metformin. Additionally, GO terms associated with Biological Process confirm enhanced mitochondrial function and efficiency as well as reduced oxidative stress. Beyond improved mitochondrial efficiency, GO terms associated with Molecular Function also suggest improved neuronal function, cell signaling, and membrane integrity. Clustering analysis identified three major gene networks driving these effects (Fig 9C). These gene clusters are linked to oxidative phosphorylation, mitochondrial gene expression, and mitochondrial biogenesis. KEGG pathway analysis further showed enrichment of pathways associated with Alzheimer’s disease and other neurodegenerative disorders, which were largely driven by changes in metabolic genes (Fig 9D). Lastly, we asked what genes and pathways were reversed or rescued with metformin treatment (Fig 9E). To do so, we investigated what genes were upregulated in APP/PS1 mice compared to WT mice, then reduced with metformin treatment or what genes were downregulated with APP/PS1 mice compared to WT mice, then increased with metformin. In Fig 9E, a Venn diagram shows 108 genes were downregulated in APP/PS1 mice and reversed with metformin, while 65 genes were upregulated in APP/PS1 mice and then reduced with metformin. We performed GO analysis on these two gene sets. Based on this analysis, metformin restored neuronal transmission, mitochondrial function, and ATP production. Conversely, metformin treatment reduced pathways associated with protein aggregation, oxidative stress, and reactive microglia. Taken together, pathway analysis suggests targeting metabolism with metformin not only improved sleep but also reduced reactive glia, protein aggregation, and mitochondrial damage.

## Discussion

Coordination between neuronal and metabolic activity is essential for the generation and maintenance of sleep, specifically slow wave sleep. Sleep impairment occurs early in the Alzheimer’s cascade and continues to worsen with disease progression (13, 14, 17). While sleep and metabolic dysfunction are often explored independently, few studies have considered how these independent risk factors and pathological hallmarks of AD interrelate. Previous work by us and others has shown that even slight changes to peripheral metabolism, such as acute hyperglycemia and hypoglycemia, can significantly alter brain metabolism and ultimately disrupt NREM sleep (43). The converse is also true, where sleep loss is known to cause changes in peripheral metabolism, including glucose intolerance and insulin resistance (22–27). Because these risk factors are linked and sleep serves as an early biomarker of disease progression in AD, we examined how metabolism and sleep interrelate and whether targeting this relationship pharmacologically could be efficacious in AD.

To explore this relationship, we first characterized how sleep and metabolism change as Aβ accumulates, as both risk factors have established bidirectional relationships with AD pathology (13, 14, 83). Regarding sleep, our studies demonstrate that Aβ accumulation is associated with NREM sleep deficits, while REM sleep is spared. EEG/EMG recordings revealed that early changes in Aβ accumulation disrupt delta power (impaired sleep homeostasis and NREM sleep quality) and alpha power (sleep fragmentation), which increases time spent awake and decreases NREM sleep. When considering the translatability of these mouse studies to humans, it suggests that Aβ pathology, in the absence of tau pathology, neurodegeneration, or other comorbidities, may have a unique sleep signature that could be leveraged as a biomarker to understand and potentially stage AD progression.

By examining plaque-associated changes in sleep and metabolism simultaneously, our study identifies interstitial fluid (ISF) lactate as a previously underappreciated metabolic regulator of sleep/wake states. While ISF lactate is known to exhibit diurnal rhythmicity and to fluctuate with sleep-wake transitions(38), prior work has largely focused on the loss of diurnal lactate rhythms at later stages of disease progression in amyloid models (41). Here, we show that disruption of lactate dynamics occurs early in disease, coinciding with NREM sleep loss, and before the loss of diurnal rhythms. The absolute concentration, diurnal rhythm, and sleep/wake fluctuations in ISF lactate appear to all be important for NREM sleep. At 6 months, ISF lactate levels fail to drop following transitions into NREM sleep in APP/PS1 mice, indicating a breakdown of the coupling between lactate and vigilance states. Importantly, this disruption in dynamics is accompanied by elevated baseline ISF lactate levels, suggesting excess lactate can contribute to sleep loss rather than serve as a passive biomarker of sleep as previously thought(38). Consistent with this idea, exogenously increasing lactate was sufficient to elevate ISF lactate levels, promote wake, and reduce sleep in the absence of amyloid pathology. Moreover, the tight coupling between ISF lactate and ISF glutamate, particularly during wake, links lactate elevations to heightened excitatory network activity, a state incompatible with the coordinated, low-frequency oscillations required for stable NREM sleep. Together with the peri-plaque enrichment of Ldha, these findings support a model in which early amyloid-associated metabolic reprogramming is biased towards lactate production, which elevates excitability and feeds forward to disrupt NREM sleep.

An important question then arose-what cell types are responsible for this increase in lactate? This work combined with our recently published studies (4, 12, 54) suggest microglia are the culprit. It is well established that microglia undergo metabolic reprogramming in response to Aβ (47, 84), but it appears their impact may be dualistic, shifting metabolism towards both a glycolytic and lipid-dependent profile. Our whole body measurements of lactate dynamics, glucose tolerance, total energy expenditure, and respiratory exchange ratio certainly support this idea. Disease reactive microglia (DAMs), a dominant feature of AD pathology, are known to increase glucose uptake in response to amyloid plaques and undergo a shift from mitochondrial oxidative metabolism to glycolysis(45, 46, 49). Other subtypes of reactive microglia, such as lipid droplet accumulating microglia (LDAMs), can store and metabolize lipids and are thought to be a main driver of AD pathology through the production of inflammatory cytokines, reactive oxygen species, and lysosomal dysfunction(47, 48). Therefore, microglia are metabolically flexible, using different fuel sources for different functions. It is still unclear, however, what the cell autonomous and non-autonomous effects of this fuel switching are. As it relates to the APP/PS1 mice, we recently demonstrated that microglia not only have the machinery to increase lactate production, but are also reduced when lactate metabolism is inhibited, suggesting lactate may be important for cell survival or proliferation (4). This is consistent with what we observed with our metformin and PLX3397 studies, where either treatment resulted in a global decrease in microglia. Importantly, both PLX3397 and acute metformin treatment reduced ISF lactate and rescued sleep deficits without altering amyloid plaque burden, suggesting that targeting microglia can improve metabolic and sleep abnormalities independent of changes in amyloid plaques. Interestingly, the data presented herein also speaks to the cell non-autonomous effects of excess lactate production by microglia, where lactate feeds forward to increase neuronal excitability and disrupt sleep. Thus, the microglial derived lactate could be serving as a neuronal stimulus to support wake and decrease sleep. Future studies that restrict lactate production in microglia are needed to solidify the role of microglial-derived lactate on both microglial and neuronal function.

Our studies also highlight how tightly coupled brain-body metabolism is, how this relates to sleep, and that disruptions to this relationship are targetable in AD. To interrogate the connection between brain and whole body metabolism, we first validated previous work that suggest Aβ deposition causes glucose intolerance in mouse models of cerebral amyloidosis using GTTs (85–87). Next, we leveraged indirect calorimetry to explore how whole body metabolism changes relative to Aβ pathology and age. We found both age and Aβ pathology decrease metabolic efficiency, leading to higher total energy expenditure across the diurnal cycle; an effect that was more pronounced in APP/PS1 mice. Notably, APP/PS1 mice showed decreased RER, reflecting greater lipid utilization and an impaired ability to switch between lipid and carbohydrate utilization across the diurnal cycle or sleep/wake states. Further, while age-related shifts in TEE and RER were associated with increased body weight, these associations were not present in APP/PS1 mice. This suggests that Aβ-related pathology, independent of other factors like diet or adiposity, can drive intrinsic changes in glucose utilization or fuel preference leading to metabolic reprogramming and inflexibility. It also suggests that an abundance of glucose, which mimics glucose intolerance or insulin resistance, may be the product of a shift in fuel preference rather than an endogenous deficit in insulin signaling or sensitivity. While the mechanism behind this fuel switch still needs further interrogation, our data does suggest that this is modifiable and reversible, with potent downstream positive effects on pathology, neuroinflammation, and sleep.

One of the most important takeaways from these studies is that metabolic dysfunction in the setting of amyloid plaques can drive changes in sleep and these changes are reversible by targeting microglia or metabolism. Importantly, existing medications like metformin could be repurposed to target metabolic inflexibility and restore sleep. Here, metformin treatment, both acute and chronic, was sufficient to reverse these metabolic deficits, restore ISF lactate rhythms, and improve NREM sleep quantity and quality. Further, these improvements occurred in our acute treatment paradigm without affecting plaque load, suggesting that amyloid plaques themselves, while associated with sleep loss, might not be the ultimate drivers of sleep loss. This is very important as we consider treatments that affect both the symptomatology of AD as well as its pathologically defined biomarkers, like amyloid, tau, and neurodegeneration. While our short-term study was not designed to alter pathology, previous studies show increasing sleep can feed forward to reduce AD-related pathology (15, 88). Consistent with these findings, our chronic metformin study reversed not only metabolic and sleep impairment but also prevented amyloid plaque formation and microglial reactivity. Together, these data demonstrate that rescuing metabolic impairments is sufficient to improve NREM sleep and restore the coupling between neuronal activity, lactate metabolism, and arousal. This study also establishes the bidirectional relationship between metabolism and sleep, underscoring the importance of metabolic flexibility to maintain sleep health. Furthermore, it highlights this relationship as a potential multifactorial target for slowing AD progression.

## Acknowledgments

We acknowledge the following grants: K01AG050719 (SLM), R01AG068330 (SLM), BrightFocus Foundation A20201775S (SLM), Coins for Alzheimer’s Trust (CART; SLM), Cure Alzheimer’s Fund (SLM), T32NS115704 (NJC), F31AG066302 (CC), T32AG033534 (CC), T32AG078110 (CA), R01AG062550 (LAJ), R01AG080589 (LAJ), and the Alzheimer’s Association (LAJ). This research was supported by an Institutional Development Award (IDeA) from the NIGMS and NIH (P30GM127211) and the NIH Center of Biomedical Research Excellence (COBRE) in CNS Metabolism (CNS-Met; P20GM148326).

## Supplemental Information

**Suppl. Fig 1.**
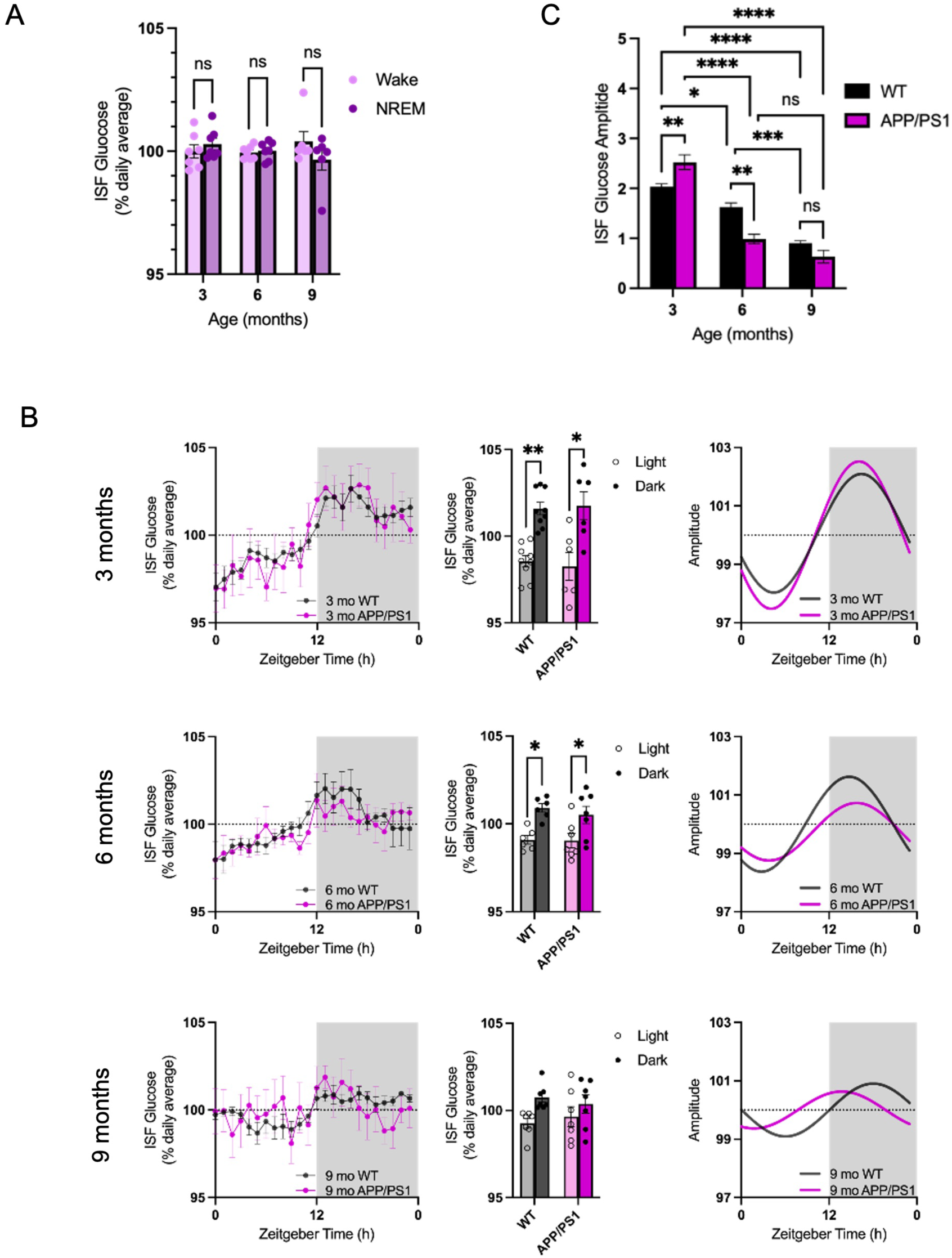
Neither WT nor APP/PS1 mice had sleep-wake fluctuations in ISF glucose at any age, despite robust diurnal rhythms in ISF glucose in young mice. (A) While fluctuations in ISF lactate serve as a biomarker for NREM and wake states and transitions, ISF glucose does not show the same relationship. (B) APP/PS1 and WT mice have robust ISF glucose diurnal rhythms, which peaks during the dark period and drops during the light period (p<0.001). Age-related loss of rhythms occurred in 9 month APP/PS1 and WT mice. (C) Cosinor analysis showed that the amplitude of ISF glucose rhythms decreased with age at 6 months, with a greater reduction in amplitude seen in APP/PS1 mice (p<0.01). Data reported as means ± SEM. *n = Q-7* mice/group. Significance determined using 2-way ANOVAs with Tukey’s post-hoc tests for multiple comparisons

**Suppl. Fig 2.**
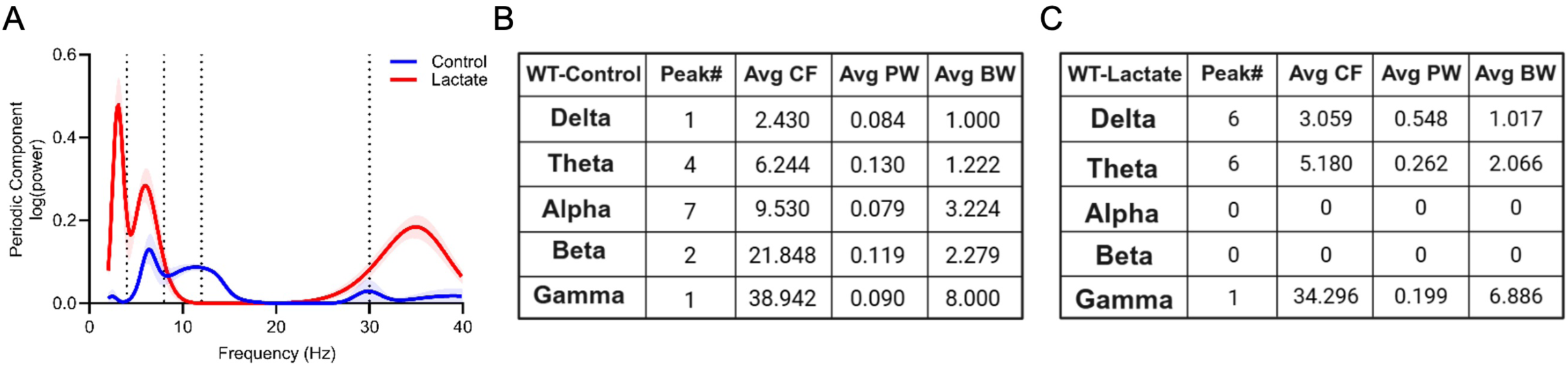
Lactate injections cause an emergence of oscillatory delta and gamma peaks during wake. (A) After a lactate injection, WT mice exhibit dominant oscillatory spectral activity across delta, theta, and gamma frequencies. (B) Representative table of detectable periodic oscillatory peaks in WT control mice and average center frequency (CF), power (PW), and bandwidth (BW). (C) Representative table of detectable periodic oscillatory peaks in WT mice after a lactate injection. Data reported as means ± SEM. *n =* 5-6 mice/group.

**Suppl. Fig 3.**
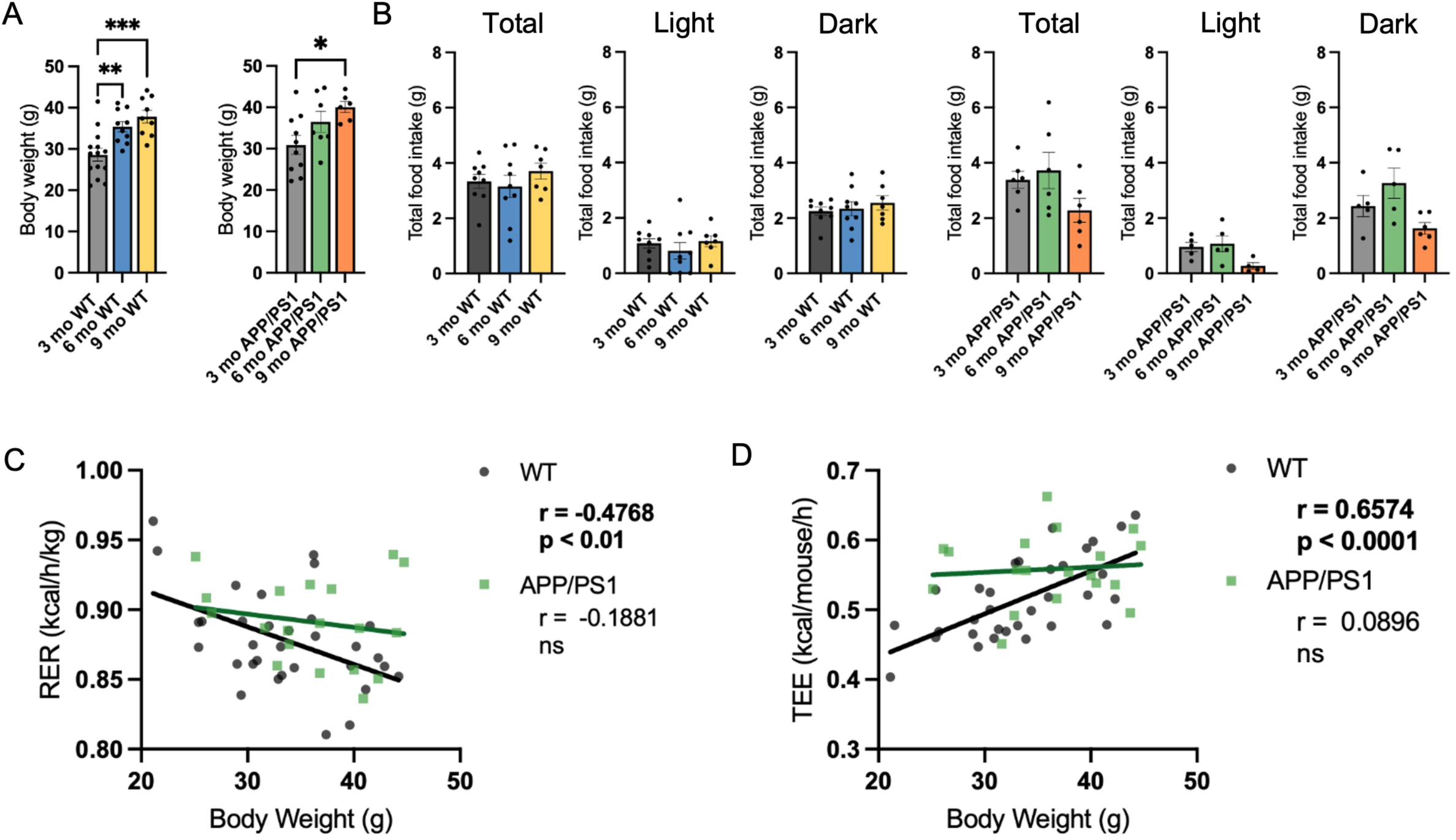
(A) Body weight increases with age in WT mice, where 6- and 9-month WT mice weigh more than 3-month WT mice (p<0.001, p<0.0001). 9 month APP/PS1 mice weight more than 3 month APP/PS1 mice (p<0.05). (B) There was no change in food intake as a function of age or genotype. (C) Body weight negatively correlated with RER in WT mice (r = -0.4878 p < 0.01). This relationship was lost in APP/PS1 mice. (D) Increased body weight was positively correlated with TEE (r = 0.6407, p < 0.0001) in WT mice. This relationship was lost in APP/PS1 mice. Data reported as means ± SEM. *n =* 6-10 mice/group. Significance determined using one-way ANOVA and Dunnett’s post-hoc tests or Pearson’s correlations. *p<0.05, **p<0.01, ***p<0.001

**Suppl. Fig. 4.**
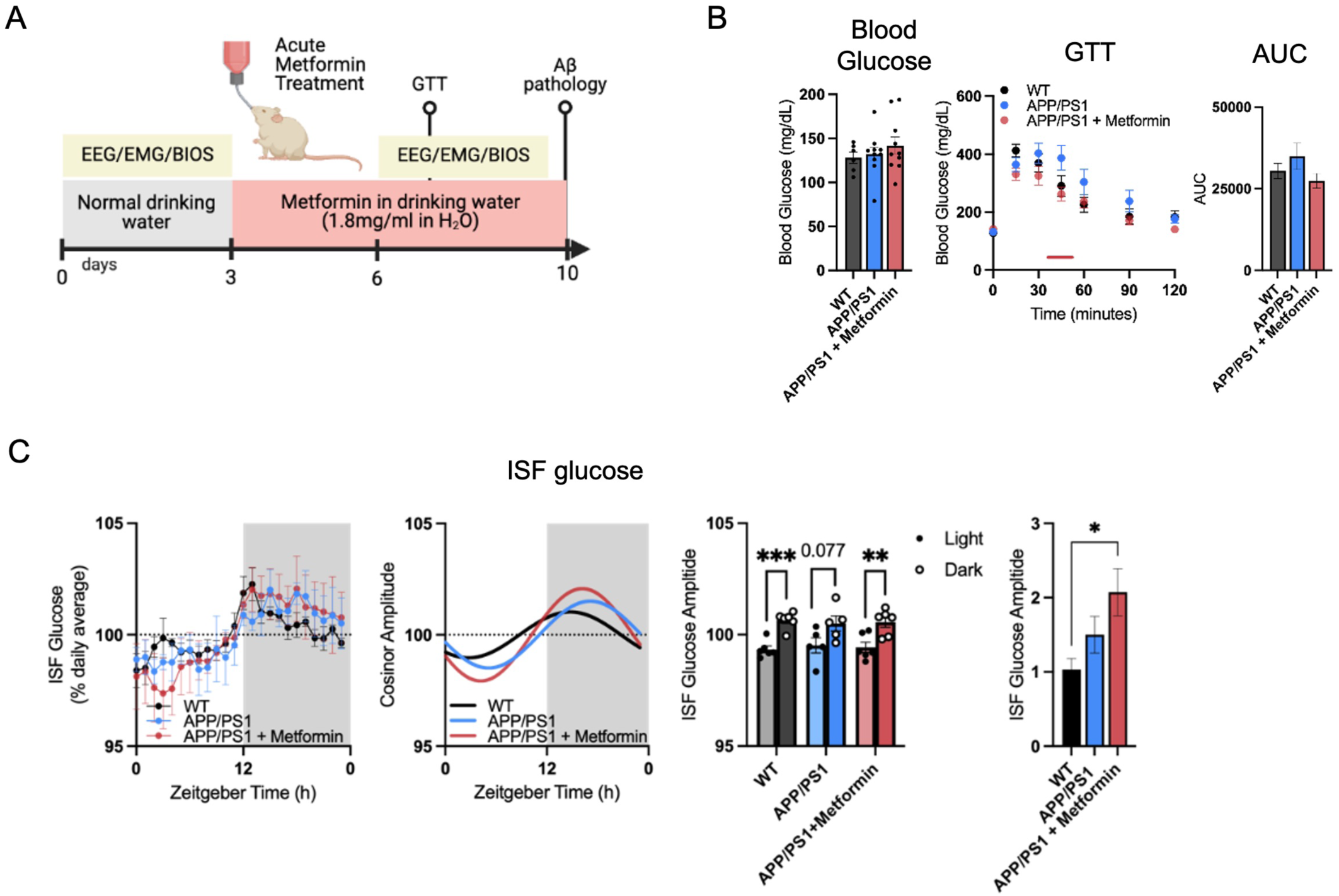
Acute metformin treatment restores glucose homeostasis within the brain and periphery. (A) Experimental design for 7-day metformin treatment. (B) Metformin improved glucose tolerance in APP/PS1 mice, as demonstrated by a faster return to baseline levels as compared to untreated APP/PS1 mice (p<0.05). Red line indicates lower blood glucose in metformin treated APP/PS1 mice as compared to controls. No change in fasted blood glucose levels or area under the curve (AUC) were observed. (C) All groups show an ISF glucose diurnal rhythm with peaks during the dark period and troughs during the light period (p<0.05). Cosinor analysis showed an increase in ISF glucose rhythm amplitude in metformin treated APP/PS1 mice. Data reported as means ± SEM. n = 4-8 mice/group. Significance determined using unpaired t-tests, Pearson’s R correlation, 2- way ANOVAs with Dunnett’s or Tukey’s correction for multiple comparisons, and 1-way ANOVAs with Sidak’s, Tukey’s, or Dunnett’s post-hoc tests. *p<0.05, **p<0.01, ***p<0.001, # p<0.0001

**Suppl. Fig 5.**
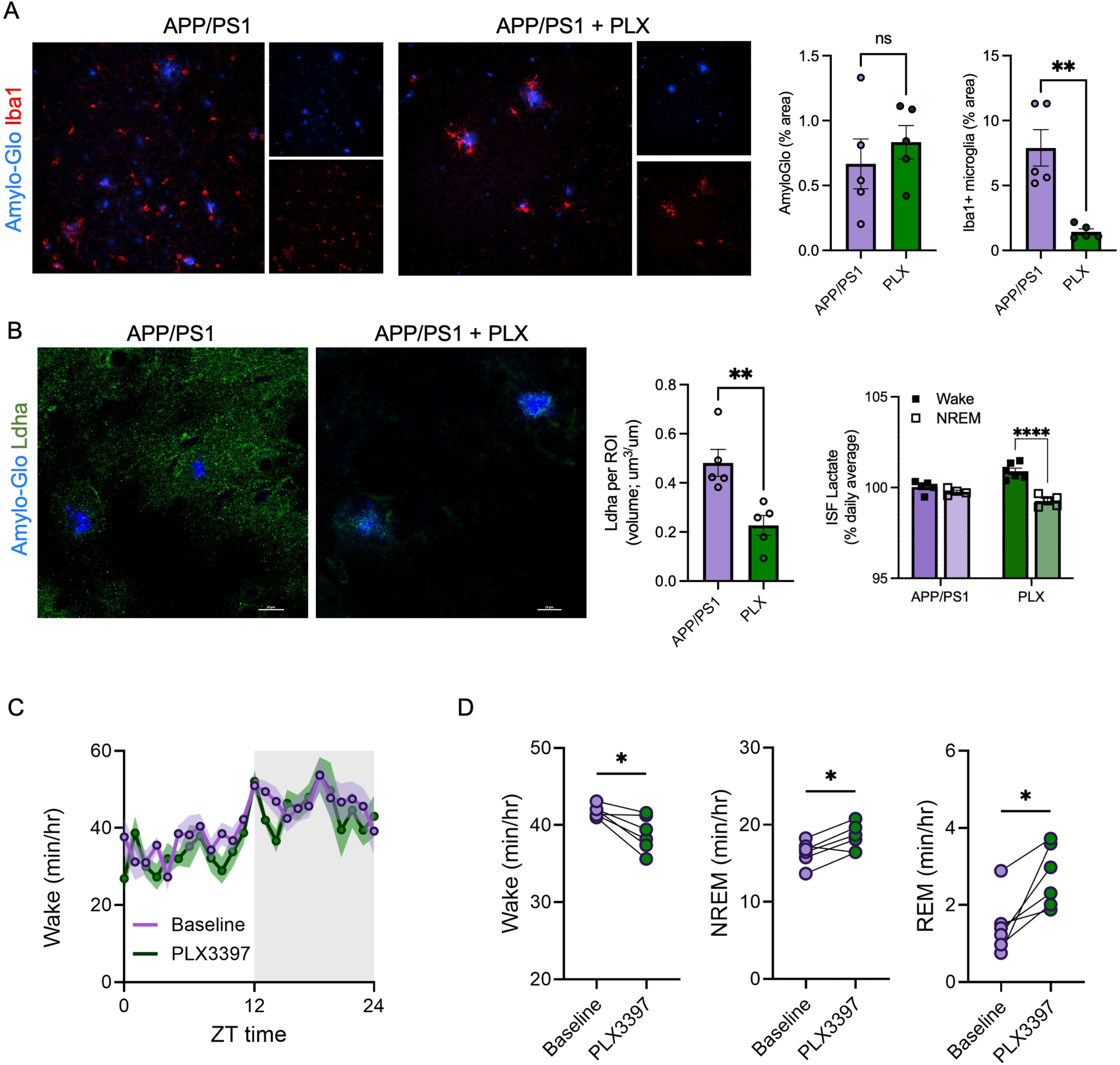
Depleting microglia is sufficient to increase sleep in 6 month APP/PS1 mice. **(A)** PLX3397 (PLX) depletes Iba1+ microglia in the cortex of 6 month APP/PS1 by 82% without affecting amyloid plaque load. (B) Total amount of Ldha is reduced with PLX3397 treated APP/PS1 mice compared to untreated APP/PS1 controls (p<0.01). PLX3397 also restores sleep/wake fluctuations in ISF lactate (p<0.0001). (C) Microglial depletion decreases the percentage of time spent wake over the 24-hour period. (D) PLX3397 decreases time spent in wake (p<0.05) and increases times spent in NREM and REM sleep (p<0.05). Data reported as means ± SEM. n = 8-11 mice/group. Significance determined using unpaired and paired t-tests. *p<0.05, **p<0.01, ***p<0.001, ****p<0.0001

**Suppl Fig. 6.**
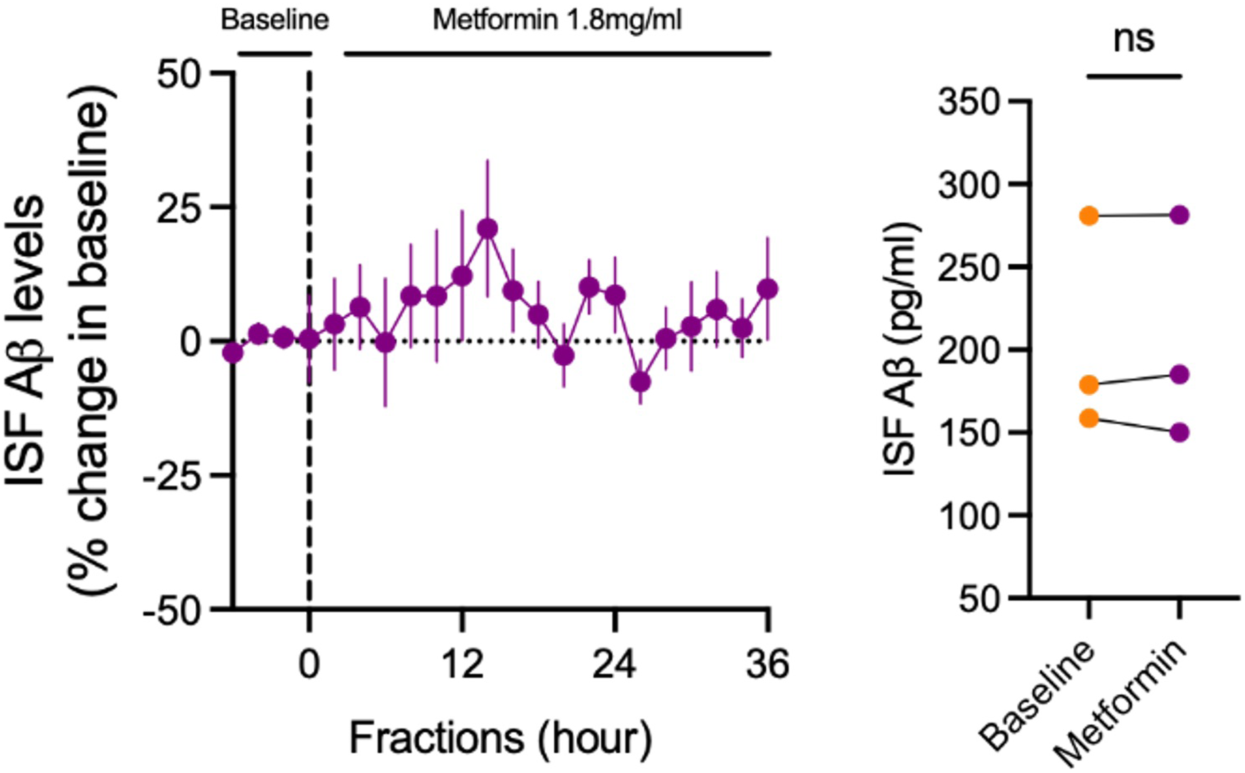
Metformin does not acutely modulate ISF Ap levels in 3 month old APP/PS1 mice. (A) Acute metformin treatment does not alter ISF Ap levels in 3 month APP/PS1 mice. Data reported as means ± SEM. *n =* 3-5 mice/group. Significance determined using paired t tests, n.s., no significance

**Suppl Fig. 7.**
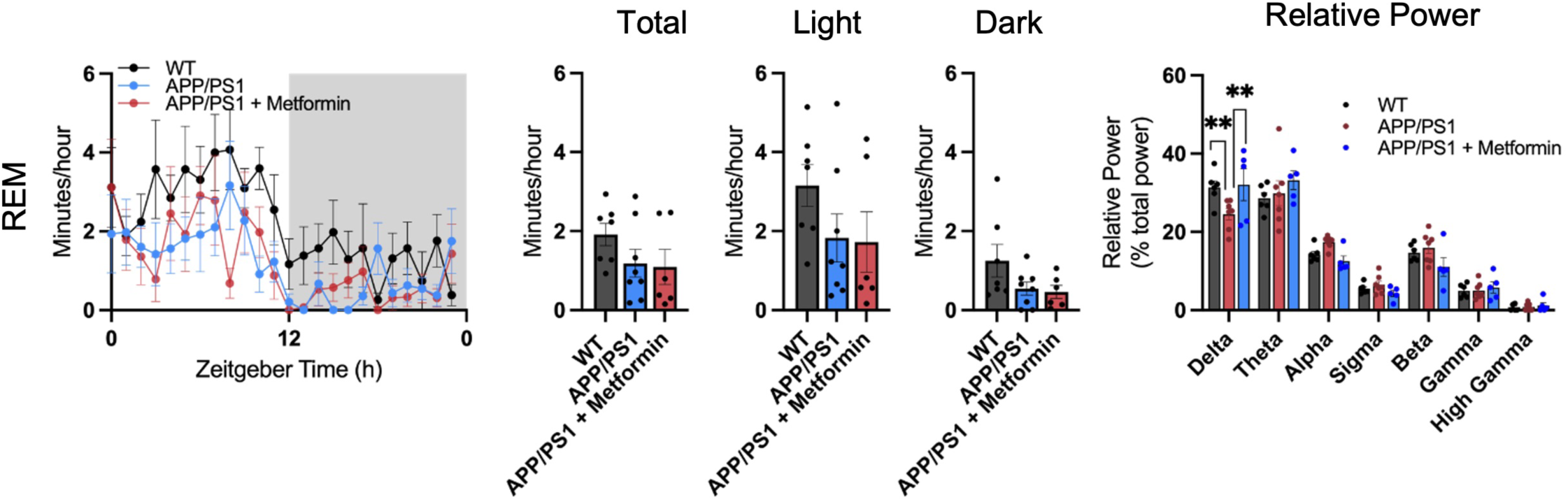
Metformin treatment does not impact total REM sleep but does normalize delta activity in APP/PS1 mice. There were no changes in time spent in REM between the groups. 6 month old APP/PS1 mice have decreased delta power during REM (p<0.01). Metformin treatment increased delta power (p<0.01) in 6 month old APP/PS1 mice compared to untreated mice. Data reported as means ± SEM. *n =* 6-8 mice/group. Significance determined using one-way or two-way ANOVAs with Dunnett’s or Tukey’s post-hoc tests for multiple comparisons and Pearson’s r correlation. **p<0.01

**Suppl. Fig 8.**
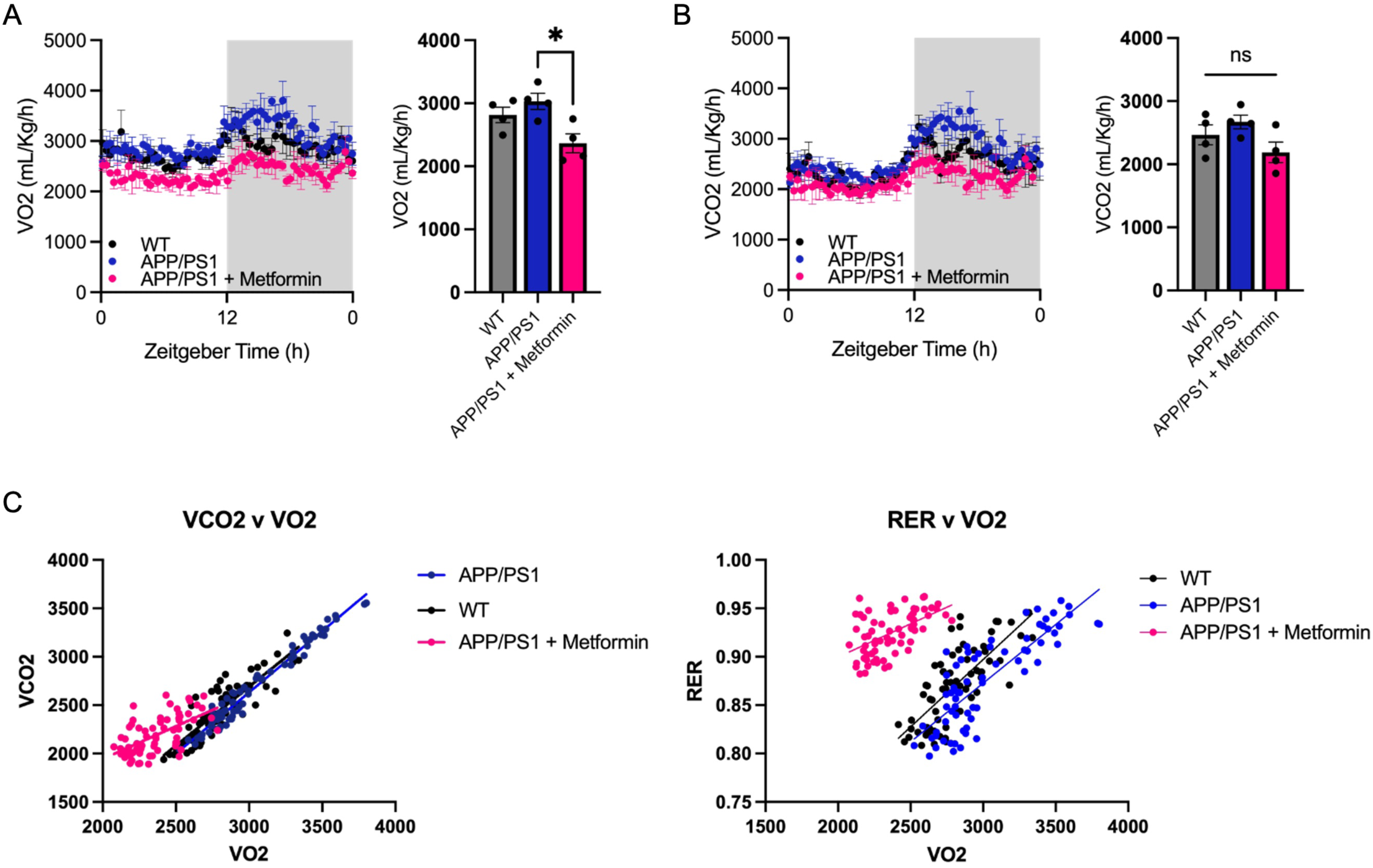
Metformin treatment reduces oxygen consumption in APP/PS1 mice. (A) VO2 is reduced in metformin treated APP/PS1 mice compared to untreated controls. (B) No change in VCO2 between groups. (C) Metformin treatment changes the relationship between VO2 and CO2 or RER. Data reported as means ± SEM. n = 4 mice/group. Significance determined using one-way ANOVA and Dunnett’s post-hoc tests or Pearson’s correlations. *p<0.05

**Suppl. Fig 9.**
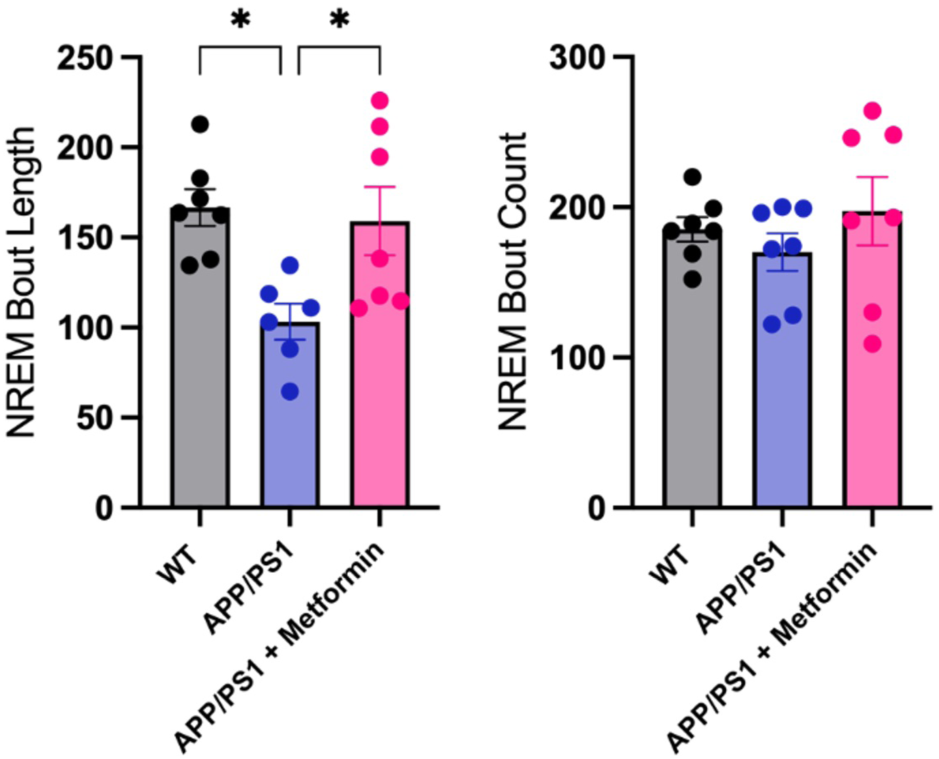
Chronic metformin treatment increases NREM bout length. NREM bout length was increased in metformin treated APP/PS1 compared to untreated mice, suggesting less NREM sleep fragmentation. The number of NREM bouts was unchanged with metformin treatment. Data reported as means ± SEM. n = 6-7 mice/group. Significance determined using one-way ANOVA and Dunnett’s post-hoc tests. *p<0.05

**Suppl. Fig 10.**
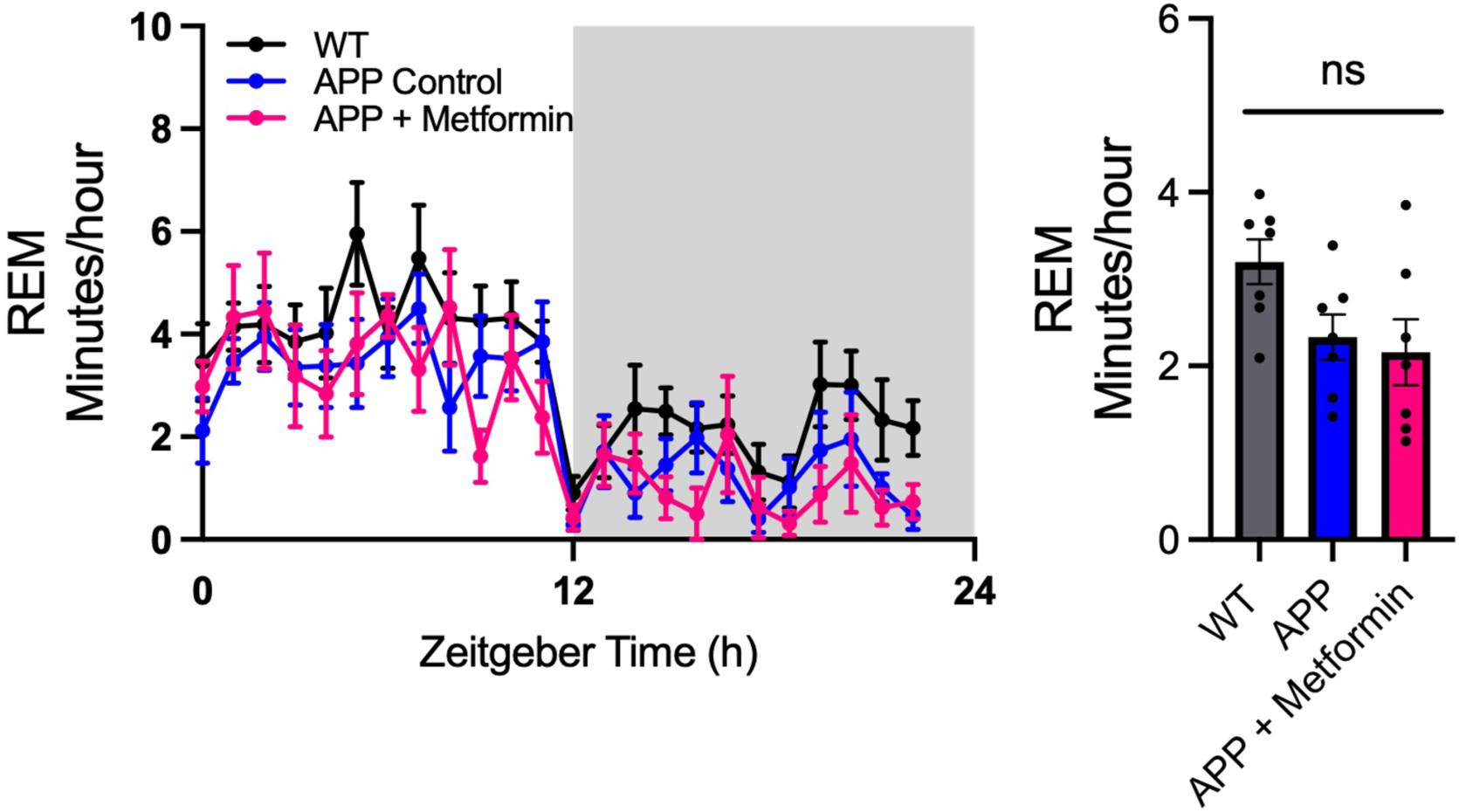
Chronic metformin treatment does not impact REM sleep. Metformin treatment in APP/PS1 mice did not impact REM sleep. Data reported as means ± SEM. n = 6-8 mice/group. Significance determined using one- or two-way AN OVA. ns, not significant

**Suppl. Fig 11.**
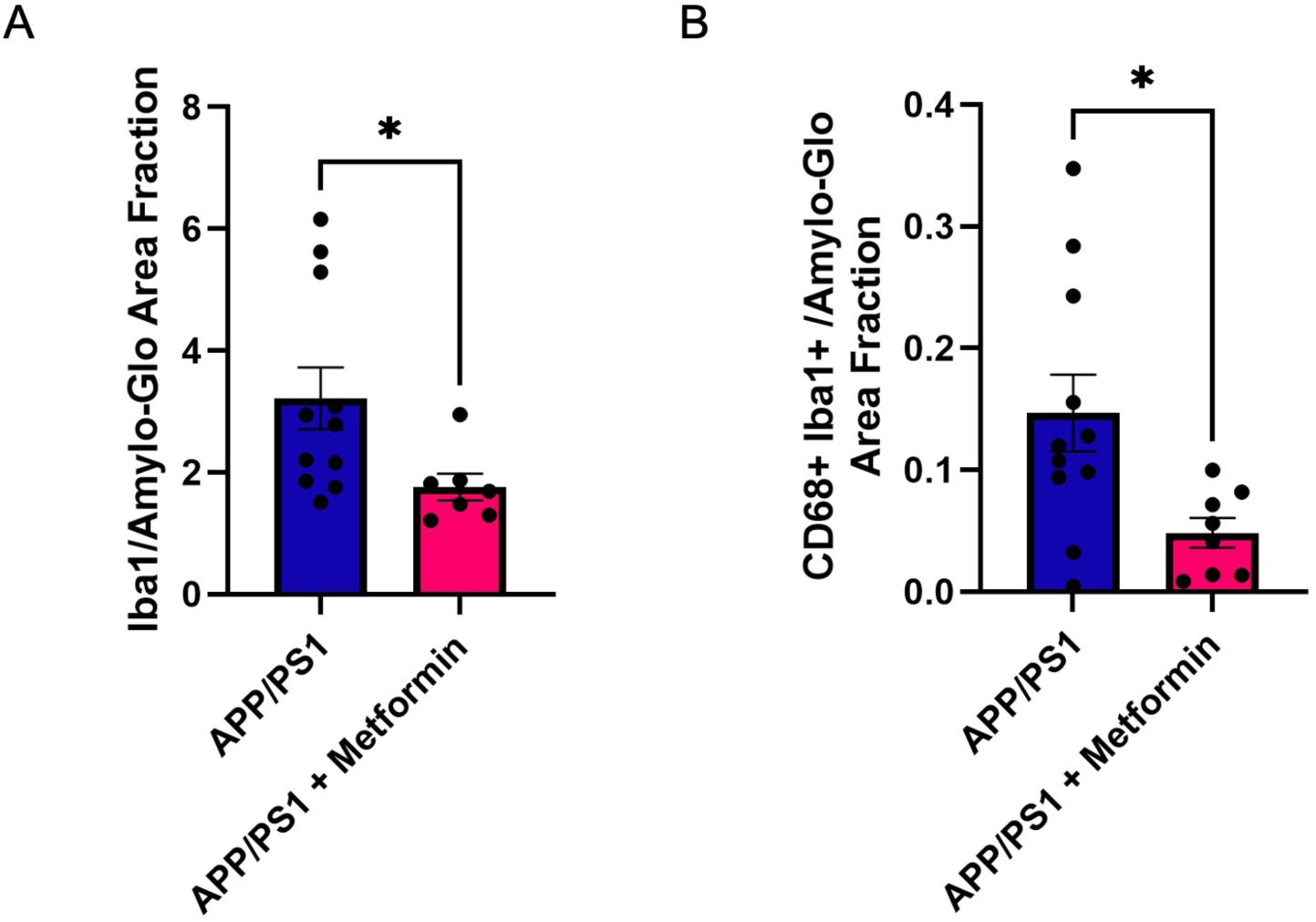
Metformin reduces the amount of microglia associating with each plaque. (A) When Iba1 is normalized to plaque amount, there is still a reduction in the number of I ba 1 + microglia. (B) This appears to be driven by CD68+lba1 +, plaque associated microglia. Data reported as means ± SEM. n = 8-11 mice/group. Significance determined using unpaired t tests. *p<0.05

**Suppl. Table 1.** JTK Analysis for rhythmicity in RER and TEE. (A) JTK analysis confirmed the presence of a diurnal rhythm in TEE across all groups. (B) JTK analysis confirmed the presence of a diurnal rhythm in RER across all groups. BH.Q = Benjamini-Hochberg procedure. ADJ.P = adjusted p-value. Period = length of cycle. Lag = ZT time of peak, Amplitude = peak expression. TEE = total energy expenditure. RER = respiratory exchange ratio.

| A |  |  |  |  |  | B |  |  |  |  |  |
| **Respiratory Exchange Ratio (RER)** |  |  |  |  |  | **Total Energy Expenditure (TEE)** |  |  |  |  |  |
| Genotype | Age (mo) | ADJ.P | Period | Lag | Amplitude | Genotype | Age (mo) | ADJ.P | Period | Lag | Amplitude |
|---|---|---|---|---|---|---|---|---|---|---|---|
| WT | **3** | **1.09E-10** | 22 | 17.5 | 0.052427 | WT | **3** | **3.37E-08** | 23 | 18.5 | 0.067386 |
| APP/PS1 | **3** | **0.000591** | 22 | 17 | 0.042376 | APP/PS1 | **3** | **4.16E-05** | 22 | 17.5 | 0.074852 |
| WT | **6** | **3.26E-09** | 22 | 16 | 0.054011 | WT | **6** | **6.09E-06** | 23 | 16.5 | 0.059574 |
| APP/PS1 | **6** | **5.79E-08** | 21 | 16 | 0.049939 | APP/PS1 | **6** | **1.63E-07** | 22 | 16.5 | 0.074276 |
| WT | **9** | **6.93E-07** | 20 | 17 | 0.037195 | WT | **9** | **1.98E-05** | 24 | 16.5 | 0.04919 |
| APP/PS1 | **9** | **9.79E-08** | 20 | 19 | 0.028265 | APP/PS1 | **9** | **9.11E-06** | 24 | 19 | 0.073662 |

**Suppl. Table 2.** JTK Analysis for rhythmicity in ISF lactate and ISF glucose. (A) JTK analysis confirmed the presence of a diurnal rhythm for ISF lactate in APP/PS1 and WT mice at 3 and 6 months. These rhythms were lost by 9 months. APP/PS1 mice also showed alterations in the period and peak of the rhythms. (B) JTK analysis confirmed the presence of a diurnal rhythm for ISF glucose in APP/PS1 and WT mice at 3 and 6 months. APP/PS1 mice lost the ISF glucose rhythm at 9 months, while the rhythm persisted in 9 mo WT mice BH.Q = Benjamini-Hochberg procedure. ADJ.P = adjusted p-value. Period = length of cycle. Lag = ZT time of peak, Amplitude = peak expression.

| A **ISF lactate** |  |  |  |  |  | B **ISF glucose** |  |  |  |  |  |
| Genotype | Age (mo) | Adjusted p value | Period | Lag | Amp | Genotype | Age (mo) | Adjusted p value | Period | Lag | Amp |
|---|---|---|---|---|---|---|---|---|---|---|---|
| WT | **3** | **1.09E-06** | 23 | 16.5 | 1.212 | WT | **3** | **4.34E-04** | 24 | 16 | 1.821 |
| WT | **6** | **2.68E-07** | 24 | 15.5 | 0.891 | WT | **6** | **1.09E-08** | 24 | 15 | 1.386 |
| WT | 9 | 1 | 23 | 17 | 0.594 | WT | **9** | **1.43E-03** | 23 | 17.5 | 0.9230 |
| APP/PS1 | **3** | **3.73E-02** | 22 | 17.5 | 0.808 | APP/PS1 | **3** | **3.18E-04** | 24 | 17 | 2.512 |
| APP/PS1 | **6** | **1.17E-02** | 23 | 17 | 0.298 | APP/PS1 | **6** | **1.89E-02** | 24 | 15 | 0.666 |
| APP/PS1 | 9 | 1 | 20 | 9 | 0.274 | APP/PS1 | 9 | 4.66E-01 | 20 | 12 | 0.555 |

**Suppl. Table 3.**
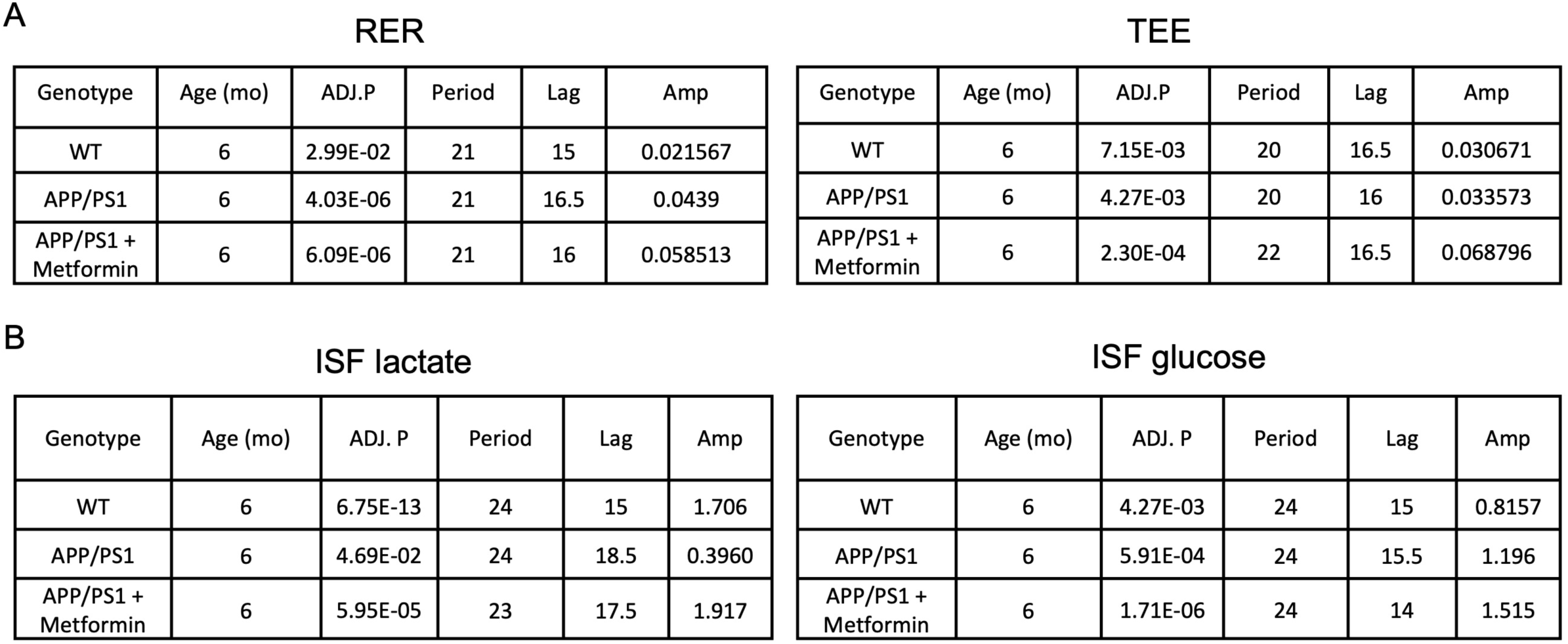
JTK Analysis of peripheral and CNS metabolic rhythms in metformin treated mice compared to untreated APP/PS1 and WT mice. (A) JTK analysis confirmed the presence of a diurnal rhythm in both RER and TEE across all groups, including WT, APP/PS1, and APP/PS1+metformin. (B) JTK analysis showed intact diurnal rhythms for ISF lactate and ISF glucose across all groups. However, the amplitude of the ISF lactate rhythm in the 6 month APP/PS1 was 76.5%. Metformin treatment restored rhythm amplitude to WT levels. ISF glucose rhythms were potentiated with metformin treatment. BH.Q = Benjamini-Hochberg procedure. ADJ.P = adjusted p-value. Period = length of cycle. Lag = ZT time of peak, AMP/Amplitude = peak expression. TEE = total energy expenditure. RER = respiratory exchange ratio.

| A |  |  |  |  |  |  |  |  |  |  |  |
| RER |  |  |  |  |  | TEE |  |  |  |  |  |
| Genotype | Age (mo) | ADJ.P | Period | Lag | Amp | Genotype | Age (mo) | ADJ.P | Period | Lag | Amp |
|---|---|---|---|---|---|---|---|---|---|---|---|
| WT | 6 | 2.99E-02 | 21 | 15 | 0.021567 | WT | 6 | 7.15E-03 | 20 | 16.5 | 0.030671 |
| APP/PS1 | 6 | 4.03E-06 | 21 | 16.5 | 0.0439 | APP/PS1 | 6 | 4.27E-03 | 20 | 16 | 0.033573 |
| APP/PS1 + Metformin | 6 | 6.09E-06 | 21 | 16 | 0.058513 | APP/PS1 + Metformin | 6 | 2.30E-04 | 22 | 16.5 | 0.068796 |
| B |  |  |  |  |  |  |  |  |  |  |  |
| ISF lactate |  |  |  |  |  | ISF glucose |  |  |  |  |  |
| Genotype | Age (mo) | ADJ. P | Period | Lag | Amp | Genotype | Age (mo) | ADJ. P | Period | Lag | Amp |
| WT | 6 | 6.75E-13 | 24 | 15 | 1.706 | WT | 6 | 4.27E-03 | 24 | 15 | 0.8157 |
| APP/PS1 | 6 | 4.69E-02 | 24 | 18.5 | 0.3960 | APP/PS1 | 6 | 5.91E-04 | 24 | 15.5 | 1.196 |
| APP/PS1 + Metformin | 6 | 5.95E-05 | 23 | 17.5 | 1.917 | APP/PS1 + Metformin | 6 | 1.71E-06 | 24 | 14 | 1.515 |

## References

1. Holtzman DM, Morris JC, Goate AM. Alzheimer’s disease: the challenge of the second century. Sci Transl Med. 2011;3(77):771.

2. Brookmeyer R, Abdalla N, Kawas CH, Corrada MM. Forecasting the prevalence of preclinical and clinical Alzheimer’s disease in the United States. Alzheimers Dement. 2018;14(2):121–9.

3. Collaborators G. Global mortality from dementia: Application of a new method and results from the Global Burden of Disease Study 2019. Alzheimers Dement (N Y). 2021;7(1):e12200.

4. Ashley CC, Constantino NJ, Pettit-Mee RJ, Snipes JA, Saito K, Irmen RE, et al. Lactate metabolism links reactive microglia, amyloid pathology, and Aβ dynamics. Journal of Neuroinflammation. 2026.

5. Crane PK, Walker R, Hubbard RA, Li G, Nathan DM, Zheng H, et al. Glucose levels and risk of dementia. N Engl J Med. 2013;369(6):540–8.

6. Baker LD, Cross DJ, Minoshima S, Belongia D, Watson GS, Craft S. Insulin resistance and Alzheimer-like reductions in regional cerebral glucose metabolism for cognitively normal adults with prediabetes or early type 2 diabetes. Arch Neurol. 2011;68(1):51–7.

7. Hiltunen LA, Keinanen-Kiukaanniemi SM, Laara EM. Glucose tolerance and cognitive impairment in an elderly population. Public Health. 2001;115(3):197–200.

8. Yaffe K, Falvey C, Hamilton N, Schwartz AV, Simonsick EM, Satterfield S, et al. Diabetes, glucose control, and 9-year cognitive decline among older adults without dementia. Arch Neurol. 2012;69(9):1170–5.

9. Takeda S, Sato N, Uchio-Yamada K, Sawada K, Kunieda T, Takeuchi D, et al. Diabetes-accelerated memory dysfunction via cerebrovascular inflammation and Aβ deposition in an Alzheimer mouse model with diabetes. Proceedings of the National Academy of Sciences. 2010;107(15):7036–41.

10. Kapogiannis D, Mattson MP. Disrupted energy metabolism and neuronal circuit dysfunction in cognitive impairment and Alzheimer’s disease. The Lancet Neurology. 2011;10(2):187–98.

11. Yan X, Hu Y, Wang B, Wang S, Zhang X. Metabolic Dysregulation Contributes to the Progression of Alzheimer’s Disease. Front Neurosci. 2020;14:530219.

12. Constantino NJ, Ashley CC, Macauley SL. The Energetic Collapse of the Alzheimer’s Brain: Metabolic Inflexibility Across Cells and Networks. J Neurochem. 2025;169(11):e70294.

13. Ju Y-ES, Lucey BP, Holtzman DM. Sleep and Alzheimer disease pathology—a bidirectional relationship. Nature Reviews Neurology. 2014;10(2):115–9.

14. Wang C, Holtzman DM. Bidirectional relationship between sleep and Alzheimer’s disease: role of amyloid, tau, and other factors. Neuropsychopharmacology. 2020;45(1):104–20.

15. Lucey BP, Hicks TJ, McLeland JS, Toedebusch CD, Boyd J, Elbert DL, et al. Effect of sleep on overnight cerebrospinal fluid amyloid β kinetics. Annals of Neurology. 2018;83(1):197–204.

16. Lucey BP, Bateman RJ. Amyloid-β diurnal pattern: possible role of sleep in Alzheimer’s disease pathogenesis. Neurobiol Aging. 2014;35 Suppl 2:S29–34.

17. Mander BA. Local Sleep and Alzheimer’s Disease Pathophysiology. Front Neurosci. 2020;14:525970.

18. Benedict C, Byberg L, Cedernaes J, Hogenkamp PS, Giedratis V, Kilander L, et al. Self-reported sleep disturbance is associated with Alzheimer’s disease risk in men. Alzheimers Dement. 2015;11(9):1090–7.

19. Chen L, Huang J, Yang L, Zeng XA, Zhang Y, Wang X, et al. Sleep deprivation accelerates the progression of alzheimer’s disease by influencing Aβ-related metabolism. Neurosci Lett. 2017;650:146–52.

20. Winer JR, Mander BA, Kumar S, Reed M, Baker SL, Jagust WJ, et al. Sleep Disturbance Forecasts β-Amyloid Accumulation across Subsequent Years. Current Biology. 2020;30(21):4291–8.e3.

21. Sprecher KE, Koscik RL, Carlsson CM, Zetterberg H, Blennow K, Okonkwo OC, et al. Poor sleep is associated with CSF biomarkers of amyloid pathology in cognitively normal adults. Neurology. 2017;89(5):445–53.

22. Spiegel K, Tasali E, Leproult R, Van Cauter E. Effects of poor and short sleep on glucose metabolism and obesity risk. Nature Reviews Endocrinology. 2009;5(5):253–61.

23. Tasali E, Leproult R, Ehrmann DA, Van Cauter E. Slow-wave sleep and the risk of type 2 diabetes in humans. Proceedings of the National Academy of Sciences. 2008;105(3):1044–9.

24. Van Cauter E, Spiegel K, Tasali E, Leproult R. Metabolic consequences of sleep and sleep loss. Sleep Med. 2008;9 Suppl 1(0 1):S23–8.

25. Knutson KL, Ryden AM, Mander BA, Van Cauter E. Role of Sleep Duration and Quality in the Risk and Severity of Type 2 Diabetes Mellitus. Archives of Internal Medicine. 2006;166(16):1768–74.

26. Herzog N, Jauch-Chara K, Hyzy F, Richter A, Friedrich A, Benedict C, et al. Selective slow wave sleep but not rapid eye movement sleep suppression impairs morning glucose tolerance in healthy men. Psychoneuroendocrinology. 2013;38(10):2075–82.

27. Stamatakis KA, Punjabi NM. Effects of Sleep Fragmentation on Glucose Metabolism in Normal Subjects. Chest. 2010;137(1):95–101.

28. Buxton OM, Pavlova M, Reid EW, Wang W, Simonson DC, Adler GK. Sleep Restriction for 1 Week Reduces Insulin Sensitivity in Healthy Men. Diabetes. 2010;59(9):2126–33.

29. Yaffe K, Falvey CM, Hamilton N, Harris TB, Simonsick EM, Strotmeyer ES, et al. Association between hypoglycemia and dementia in a biracial cohort of older adults with diabetes mellitus. JAMA Intern Med. 2013;173(14):1300–6.

30. Huang CC, Chung CM, Leu HB, Lin LY, Chiu CC, Hsu CY, et al. Diabetes mellitus and the risk of Alzheimer’s disease: a nationwide population-based study. PLoS One. 2014;9(1):e87095.

31. Sims-Robinson C, Kim B, Rosko A, Feldman EL. How does diabetes accelerate Alzheimer disease pathology? Nat Rev Neurol. 2010;6(10):551–9.

32. Nowak N, Gaisl T, Miladinovic D, Marcinkevics R, Osswald M, Bauer S, et al. Rapid and reversible control of human metabolism by individual sleep states. Cell Reports. 2021;37(4).

33. Kayaba M, Park I, Iwayama K, Seya Y, Ogata H, Yajima K, et al. Energy metabolism differs between sleep stages and begins to increase prior to awakening. Metabolism. 2017;69:14–23.

34. Nofzinger EA, Buysse DJ, Miewald JM, Meltzer CC, Price JC, Sembrat RC, et al. Human regional cerebral glucose metabolism during non-rapid eye movement sleep in relation to waking. Brain. 2002;125(5):1105–15.

35. DiNuzzo M, Nedergaard M. Brain energetics during the sleep–wake cycle. Current Opinion in Neurobiology. 2017;47:65–72.

36. Dash MB, Bellesi M, Tononi G, Cirelli C. Sleep/wake dependent changes in cortical glucose concentrations. Journal of Neurochemistry. 2013;124(1):79–89.

37. Constantino NJ, Carroll CM, Williams HC, Vekaria HJ, Yuede CM, Saito K, et al. ATP-sensitive potassium channels alter glycolytic flux to modulate cortical activity and sleep. Proc Natl Acad Sci U S A. 2025;122(8):e2416578122.

38. Naylor E, Aillon DV, Barrett BS, Wilson GS, Johnson DA, Johnson DA, et al. Lactate as a biomarker for sleep. Sleep. 2012;35(9):1209–22.

39. Dash MB, Bellesi M, Tononi G, Cirelli C. Sleep/wake dependent changes in cortical glucose concentrations. J Neurochem. 2013;124(1):79–89.

40. Carroll CM, Stanley M, Raut RV, Constantino NJ, Irmen RE, Mitra A, et al. Acute hyper- and hypoglycemia uncouples the metabolic cooperation between glucose and lactate to disrupt sleep. bioRxiv. 2022.

41. Roh JH, Huang Y, Bero AW, Kasten T, Stewart FR, Bateman RJ, et al. Disruption of the sleep-wake cycle and diurnal fluctuation of beta-amyloid in mice with Alzheimer’s disease pathology. Sci Transl Med. 2012;4(150):150ra22.

42. Naylor E, Aillon D, Barrett B, Wilson G, Johnson D, Johnson D, et al. Lactate as a Biomarker for Sleep. Sleep. 2012; 35(9):1209–22.

43. Carroll CM, Stanley M, Raut RV, Constantino NJ, Irmen RE, Mitra A, et al. Acute hyper- and hypoglycemia uncouples the metabolic cooperation between glucose and lactate to disrupt sleep. bioRxiv. 2022:2022.09.15.507967.

44. Dash MB, Tononi G, Cirelli C. Extracellular Levels of Lactate, but Not Oxygen, Reflect Sleep Homeostasis in the Rat Cerebral Cortex. Sleep. 2012;35(7):909–19.

45. Choi H, Choi Y, Lee EJ, Kim H, Lee Y, Kwon S, et al. Hippocampal glucose uptake as a surrogate of metabolic change of microglia in Alzheimer’s disease. Journal of Neuroinflammation. 2021;18(1):190.

46. Xiang X, Wind K, Wiedemann T, Blume T, Shi Y, Briel N, et al. Microglial activation states drive glucose uptake and FDG-PET alterations in neurodegenerative diseases. Science Translational Medicine. 2021;13(615):eabe5640.

47. Baik SH, Kang S, Lee W, Choi H, Chung S, Kim J-I, et al. A Breakdown in Metabolic Reprogramming Causes Microglia Dysfunction in Alzheimer’s Disease. Cell Metabolism. 2019;30(3):493–507.e6.

48. Marschallinger J, Iram T, Zardeneta M, Lee SE, Lehallier B, Haney MS, et al. Lipid-droplet-accumulating microglia represent a dysfunctional and proinflammatory state in the aging brain. Nature Neuroscience. 2020;23(2):194–208.

49. Keren-Shaul H, Spinrad A, Weiner A, Matcovitch-Natan O, Dvir-Szternfeld R, Ulland TK, et al. A unique microglia type associated with restricting development of Alzheimer’s disease. Cell. 2017;169(7):1276–90. e17.

50. Rogers J, Strohmeyer R, Kovelowski C, Li R. Microglia and inflammatory mechanisms in the clearance of amyloid β peptide. Glia. 2002;40(2):260–9.

51. Heneka MT, Carson MJ, El Khoury J, Landreth GE, Brosseron F, Feinstein DL, et al. Neuroinflammation in Alzheimer’s disease. The Lancet Neurology. 2015;14(4):388–405.

52. Maphis N, Xu G, Kokiko-Cochran ON, Jiang S, Cardona A, Ransohoff RM, et al. Reactive microglia drive tau pathology and contribute to the spreading of pathological tau in the brain. Brain. 2015;138(6):1738–55.

53. Quick JD, Silva C, Wong JH, Lim KL, Reynolds R, Barron AM, et al. Lysosomal acidification dysfunction in microglia: an emerging pathogenic mechanism of neuroinflammation and neurodegeneration. Journal of Neuroinflammation. 2023;20(1):185.

54. Constantino NJ, Irmen RE, Lanning MJ, Turner SM, Ashley CC, Carroll CM, et al. Early microglial response to amyloid plaques drives sleep loss in Alzheimer’s disease. Alzheimers Dement. 2026;22(6):e71579.

55. Jankowsky JL, Fadale DJ, Anderson J, Xu GM, Gonzales V, Jenkins NA, et al. Mutant presenilins specifically elevate the levels of the 42 residue β-amyloid peptide in vivo: evidence for augmentation of a 42-specific γ secretase. Human Molecular Genetics. 2003;13(2):159–70.

56. Grizzanti J, Moritz WR, Pait MC, Stanley M, Kaye SD, Carroll CM, et al. KATP channels are necessary for glucose-dependent increases in amyloid-beta and Alzheimer’s disease-related pathology. JCI Insight. 2023;8(10).

57. Pait MC, Kaye SD, Su Y, Kumar A, Singh S, Gironda SC, et al. Novel method for collecting hippocampal interstitial fluid extracellular vesicles (EV(ISF)) reveals sex-dependent changes in microglial EV proteome in response to Abeta pathology. J Extracell Vesicles. 2024;13(1):e12398.

58. Day SM, Gironda SC, Clarke CW, Snipes JA, Nicol NI, Kamran H, et al. Ethanol exposure alters Alzheimer’s-related pathology, behavior, and metabolism in APP/PS1 mice. Neurobiol Dis. 2023;177:105967.

59. Barini E, Antico O, Zhao Y, Asta F, Tucci V, Catelani T, et al. Metformin promotes tau aggregation and exacerbates abnormal behavior in a mouse model of tauopathy. Mol Neurodegener. 2016;11:16.

60. Salvatore SV, Lambert PM, Benz A, Rensing NR, Wong M, Zorumski CF, et al. Periodic and aperiodic changes to cortical EEG in response to pharmacological manipulation. J Neurophysiol. 2024;131(3):529–40.

61. Irmen RE, Turner SM, Snipes JA, Williams HC, Viswanathan VG, Hunt JB, et al. Tau pathology reprograms glucose metabolism to support glutamatergic activity and excitatory imbalance. bioRxiv. 2025.

62. Macauley SL, Stanley M, Caesar EE, Yamada SA, Raichle ME, Perez R, et al. Hyperglycemia modulates extracellular amyloid-beta concentrations and neuronal activity in vivo. J Clin Invest. 2015;125(6):2463–7.

63. Musiek ES, Lim MM, Yang G, Bauer AQ, Qi L, Lee Y, et al. Circadian clock proteins regulate neuronal redox homeostasis and neurodegeneration. J Clin Invest. 2013;123(12):5389–400.

64. Bero AW, Yan P, Roh JH, Cirrito JR, Stewart FR, Raichle ME, et al. Neuronal activity regulates the regional vulnerability to amyloid-β deposition. Nature Neuroscience. 2011;14(6):750–6.

65. Roh JH, Huang Y, Bero AW, Kasten T, Stewart FR, Bateman RJ, et al. Disruption of the Sleep-Wake Cycle and Diurnal Fluctuation of Amyloid in Mice with Alzheimer’s Disease Pathology. Science Translational Medicine. 2012;4(150):150ra22–ra22.

66. Sheehan PW, Fass SB, Sapkota D, Kang S, Hollis HC, Lawrence JH, et al. A glial circadian gene expression atlas reveals cell-type and disease-specific reprogramming in response to amyloid pathology or aging. Nat Neurosci. 2025;28(11):2366–79.

67. Tononi G, Cirelli C. Sleep and synaptic homeostasis: a hypothesis. Brain Research Bulletin. 2003;62(2):143–50.

68. Riedner BA, Goldstein MR, Plante DT, Rumble ME, Ferrarelli F, Tononi G, et al. Regional Patterns of Elevated Alpha and High-Frequency Electroencephalographic Activity during Nonrapid Eye Movement Sleep in Chronic Insomnia: A Pilot Study. Sleep. 2016;39(4):801–12.

69. Wisor JP, Rempe MJ, Schmidt MA, Moore ME, Clegern WC. Sleep slow-wave activity regulates cerebral glycolytic metabolism. Cereb Cortex. 2013;23(8):1978–87.

70. Rempe MJ, Wisor JP. Cerebral lactate dynamics across sleep/wake cycles. Front Comput Neurosci. 2014;8:174.

71. Donoghue T, Haller M, Peterson EJ, Varma P, Sebastian P, Gao R, et al. Parameterizing neural power spectra into periodic and aperiodic components. Nat Neurosci. 2020;23(12):1655–65.

72. Xie Z, Bailey A, Kuleshov MV, Clarke DJB, Evangelista JE, Jenkins SL, et al. Gene Set Knowledge Discovery with Enrichr. Curr Protoc. 2021;1(3):e90.

73. Kuleshov MV, Jones MR, Rouillard AD, Fernandez NF, Duan Q, Wang Z, et al. Enrichr: a comprehensive gene set enrichment analysis web server 2016 update. Nucleic Acids Res. 2016;44(W1):W90–7.

74. Chen EY, Tan CM, Kou Y, Duan Q, Wang Z, Meirelles GV, et al. Enrichr: interactive and collaborative HTML5 gene list enrichment analysis tool. BMC Bioinformatics. 2013;14:128.

75. Yki-Jarvinen H. Acute and chronic effects of hyperglycaemia on glucose metabolism: implications for the development of new therapies. Diabet Med. 1997;14 Suppl 3:S32–7.

76. Schneider J, Erren T, Zofel P, Kaffarnik H. Metformin-induced changes in serum lipids, lipoproteins, and apoproteins in non-insulin-dependent diabetes mellitus. Atherosclerosis. 1990;82(1-2):97–103.

77. Tahmi M, Benitez R, Luchsinger JA. Metformin as a Potential Prevention Strategy for Alzheimer’s Disease and Alzheimer’s Disease Related Dementias. J Alzheimers Dis. 2024;101(s1):S345–S56.

78. Foretz M, Guigas B, Viollet B. Metformin: update on mechanisms of action and repurposing potential. Nat Rev Endocrinol. 2023;19(8):460–76.

79. Ou Z, Kong X, Sun X, He X, Zhang L, Gong Z, et al. Metformin treatment prevents amyloid plaque deposition and memory impairment in APP/PS1 mice. Brain Behav Immun. 2018;69:351–63.

80. Lu XY, Huang S, Chen QB, Zhang D, Li W, Ao R, et al. Metformin Ameliorates Abeta Pathology by Insulin-Degrading Enzyme in a Transgenic Mouse Model of Alzheimer’s Disease. Oxid Med Cell Longev. 2020;2020:2315106.

81. Chen Y, Zhao S, Fan Z, Li Z, Zhu Y, Shen T, et al. Metformin attenuates plaque-associated tau pathology and reduces amyloid-beta burden in APP/PS1 mice. Alzheimers Res Ther. 2021;13(1):40.

82. Challoner DR, Steinberg D. Oxidative metabolism of myocardium as influenced by fatty acids and epinephrine. Am J Physiol. 1966;211(4):97–902.

83. Oh H, Madison C, Baker S, Rabinovici G, Jagust W. Dynamic relationships between age, amyloid-β deposition, and glucose metabolism link to the regional vulnerability to Alzheimer’s disease. Brain. 2016;139(8):2275–89.

84. Chen H, Guo Z, Sun Y, Dai X. The immunometabolic reprogramming of microglia in Alzheimer’s disease. Neurochemistry International. 2023;171:105614.

85. Macklin L, Griffith CM, Cai Y, Rose GM, Yan X-X, Patrylo PR. Glucose tolerance and insulin sensitivity are impaired in APP/PS1 transgenic mice prior to amyloid plaque pathogenesis and cognitive decline. Experimental Gerontology. 2017;88:9–18.

86. Pedrós I, Petrov D, Allgaier M, Sureda F, Barroso E, Beas-Zarate C, et al. Early alterations in energy metabolism in the hippocampus of APPswe/PS1dE9 mouse model of Alzheimer’s disease. Biochimica et Biophysica Acta (BBA) - Molecular Basis of Disease. 2014;1842(9):1556–66.

87. Hiltunen M, Khandelwal VK, Yaluri N, Tiilikainen T, Tusa M, Koivisto H, et al. Contribution of genetic and dietary insulin resistance to Alzheimer phenotype in APP/PS1 transgenic mice. Journal of cellular and molecular medicine. 2012;16(6):1206–22.

88. Kang J-E, Lim MM, Bateman RJ, Lee JJ, Smyth LP, Cirrito JR, et al. Amyloid Dynamics Are Regulated by Orexin and the Sleep-Wake Cycle. Science. 2009;326(5955):1005–7.

